# The bacterial small protein ZinP is required for efficient ribosome assembly during zinc limitation

**DOI:** 10.64898/2026.12.18.775109

**Authors:** Dmitriy Ignatov, Nicholas A. Faiola, Simon Malte Lauer, Angel Nikolov, Abbey Behler, Giselle Jimenez, Natalie Pushlar, Reid Wilkening, Karin Hahnke, Kathirvel Alagesan, Florian Kondrot, Rina Ahmed-Begrich, Vivekanandan Shanmuganathan, Jörg Bürger, Tarek Hilal, Lindsey Burcham, Laura Cook, Emmanuelle Charpentier

## Abstract

Zinc is a metal essential for bacterial physiology. Several ribosomal proteins bind zinc and can serve as intracellular zinc reservoirs. Under zinc-limiting conditions, bacteria remodel their ribosomes by replacing zinc-binding ribosomal proteins with alternative, zinc-independent paralogs. During infection, pathogenic bacteria face host-imposed zinc restriction and have evolved strategies to cope with this deficiency. The small protein ZinP is present in genomes of several pathogenic bacteria, and was shown to be induced in a variety of infection models. In this study, we show that *zinP* expression is controlled by the transcriptional regulators Zur and AdcR, and is strongly induced under zinc-deficient conditions. Using cryo-electron microscopy, we demonstrate that in *Streptococcus pyogenes*, ZinP incorporates into the 50S ribosomal subunit and replaces the zinc-binding ribosomal protein bL36. ZinP exhibits a divergent structure from that of bL36, suggesting that these proteins are not paralogs; rather, under zinc limitation, ZinP acts as a functional analog of bL36 to enable the assembly of the 50S subunit. Deletion of *zinP* in *S. pyogenes* results in only a moderate phenotype under zinc-limited conditions *in vitro* and does not significantly affect virulence in mouse infection models. In contrast, deletion of *zinP* in *S. agalactiae* results in significant colonization deficiencies in a murine vaginal colonization model and attenuates virulence in a systemic infection model. Together, these findings establish ZinP as a structurally distinct analog of bL36 and reveal the contributions of ZinP to bacterial adaptation during colonization and infection.

**Significance statement:** Ribosomes are macromolecular assemblies consisting of ribosomal RNAs and several dozen proteins. In addition to their primary function – protein synthesis – ribosomes participate in the homeostasis of the essential metal zinc. Recent studies on pathogenic bacteria have identified a small protein, ZinP, whose expression is strongly induced upon zinc limitation and during infection. In this study, we show that ZinP is required for proper assembly of bacterial ribosomes in zinc-limiting environments. We also study the role of ZinP during infection: in some pathogenic bacteria, the absence of ZinP negatively affects the ability to cause infection, whereas in other species, the role of ZinP is limited.

## Introduction

Zinc, a micronutrient essential to all domains of life, plays critical roles in enzymatic catalysis, protein structure stabilization, and cellular signaling (1). In bacteria, zinc homeostasis is tightly regulated and is particularly important for pathogenic species to survive and evade immune defenses. During infection, local zinc levels can be low, as the host sequesters zinc and other essential metals to deprive pathogens of them using proteins such as calprotectin and calgranulin C, a phenomenon also known as “nutritional immunity” (2, 3). These host-mounted defenses have prompted bacteria to develop various mechanisms to compensate for the limited supply of metals during infection (4, 5).

In bacteria, most of the intracellular zinc resides in the ribosome (6). Bacterial genomes often encode paralogs of one or more zinc binding ribosomal proteins, including the 50S ribosomal proteins bL31, bL33, bL36 and the 30S ribosomal protein uS14. For each pair, typically, one protein contains a zinc-binding CxxC motif (designated as C+), while the other does not bind zinc (designated as C−) (7). The C− paralogs are expressed during zinc limitation and substitute the C+ paralogs, creating a mechanism by which bacteria modulate zinc metabolism (8). For example, in *Bacillus subtilis*, bL31 (C−) acts as a zinc mobilization system, substituting bL31 (C+) protein within ribosomes during zinc limitation. The zinc-binding paralog is degraded, releasing zinc that can be used for other processes (9–11). In contrast, it has been proposed that the switch between uS14 paralogs in *B. subtilis* acts as a fail-safe system. In the absence of zinc, uS14 (C+) fails to bind to the ribosome, which impairs the assembly of 30S subunits. uS14 (C−) can then replace the zinc-binding paralog, thereby enabling the assembly of functional ribosomes (12).

The ribosomal protein bL36 is the smallest and most basic protein in the 50S subunit of the bacterial ribosome. The protein is located near the L7/L12 stalk of the 50S subunit and forms extensive contacts with helices H42, H89, H91 and H97 of the 23S ribosomal RNA (rRNA), thereby playing a significant role in organizing the structure of the 23S rRNA (13, 14). The growth of an *E. coli* strain lacking ribosomal protein bL36 is slowed, and the ribosomes of this strain exhibit lower translation fidelity as well as reduced activity in an *in vitro* translation reaction (15, 16). The bL36 sequence often contains a CxxC…CxxxxH motif that coordinates Zn^2+^ ion (17). Most bacteria possess the zinc-binding C+ version of the bL36 protein; however, in Proteobacteria, the C− version has evolved, and some species of Proteobacteria, such as *E. coli*, *Pseudomonas aeruginosa*, *Vibrio cholerae*, and *Neisseria meningitidis*, have both C+ and C− paralogs (7, 18). In *E. coli* and *P. aeruginosa*, expression of the C− paralog is strongly upregulated in response to zinc limitation (19, 20).

A small RNA called ZinS (RsaX20) was recently characterized in *Staphylococcus aureus* and was found to be upregulated under zinc-deficient conditions (21–23). ZinS was shown to negatively regulate the expression of the zinc-dependent alcohol dehydrogenase Adh. More specifically, the 3′ untranslated region of ZinS base-pairs with the ribosome-binding site of the *adh* mRNA, thereby repressing translation (23). During colonization and infection of the host, homologs of ZinS are markedly induced across diverse Gram-positive pathogens, including *Streptococcus agalactiae* (Group B Streptococcus, GBS) (24–26), *Streptococcus pyogenes* (Group A Streptococcus, GAS) (27, 28), and *S. aureus* (22). It has been predicted that ZinS encodes a small protein, ZinP; however, its function has not yet been investigated.

In this study, we show that the small protein ZinP is upregulated during zinc-deficient conditions and that it interacts with the 50S subunit of the ribosome. The protein substitutes for the C+ version of the ribosomal protein bL36 and is required for the late stages of ribosome assembly. Unlike the C− versions of ribosomal proteins, which structurally mimic their C+ paralogs, ZinP exhibits a fold that is completely different from that of bL36. ZinP is dispensable for *S. pyogenes* growth under zinc limitation *in vitro* and during infection in mice. In contrast, deletion of the *zinP* gene in *S. agalactiae* results in significant deficiencies in colonization in a murine vaginal colonization model and attenuated virulence in a systemic infection model. Using calprotectin-knockout mice, this colonization defect could be reversed, indicating that ZinP plays an important role in host interactions during periods of metal stress.

## Results

### Zinc deficiency induces the expression of *zinP* in Gram-positive bacteria

At the outset of our study, we searched for homologs of the small protein ZinP encoded by the small RNA ZinS (RsaX20). Homologs of ZinP are present in multiple species of the order Lactobacillales and in some species of the order Bacillales (SI Appendix, Fig. S1). Alignment of ZinP sequences from evolutionarily distant species shows a high degree of overall conservation and several highly conserved positions (Fig. 1A). Analysis of the gene neighborhood (Fig. 1B and SI Appendix, Fig. S2) shows that, in some species, the *zinP* gene is clustered with genes involved in the response to zinc deficiency: the zinc transporter *adcABC* (29), the metal-binding GTPase *yejR* (30) and the C− versions of ribosomal proteins uS14 (*rpsN*) and bL33 (*rpmG*).

**Figure 1.**
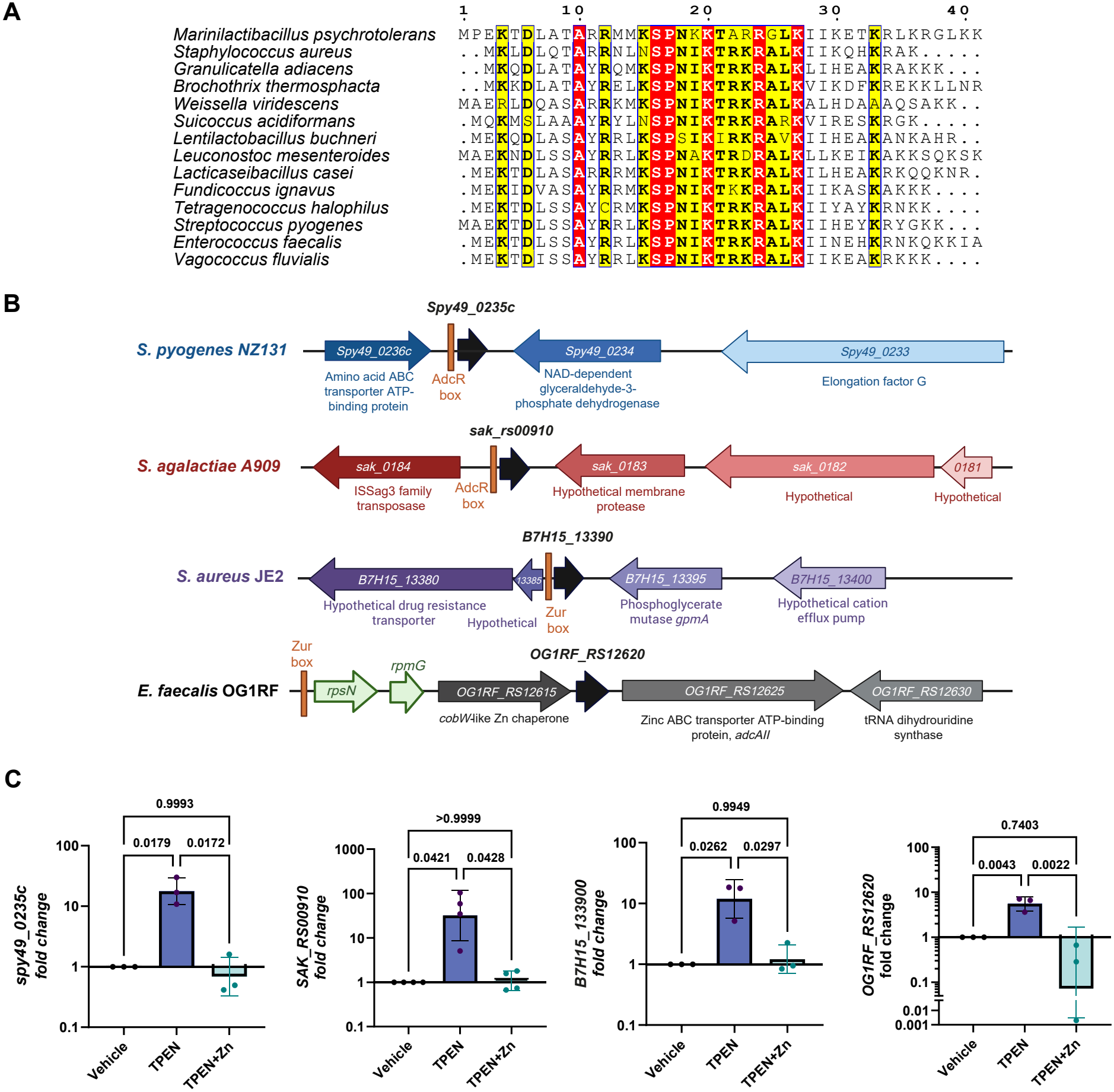
Homologs of ZinP in different species. **(A)** Multiple sequence alignment of *zinP* homologs from different bacterial species. Sequences of homologs from evolutionarily distant species were retrieved from the InterPro database (54) and aligned using Clustal Omega (57). Strictly conserved residues are shown on a red background and residues with more than 80% conservation – on a yellow background. **(B)** Genetic neighborhoods of *zinP* homologs (depicted by black arrows) in pathogenic species. Zinc-dependent transcriptional regulator binding motifs (Zur or AdcR boxes) are indicated by dark orange vertical bars. The figure was created in BioRender. **(C)** Zinc starvation induces the expression of *zinP* homologs across diverse species. Mid-exponential growth phase cells were treated with vehicle (ethanol), 40 µM of the metal chelator TPEN, or 40 µM TPEN supplemented with 200 µM ZnSO_4_. Relative mRNA expression fold-changes were determined via qRT-PCR using the ΔΔCt method for *S. pyogenes* strain NZ131 (*spy49_0235c*), *S. agalactiae* strain A909 (*SAK_RS00910*), *S. aureus* strain JE2 (*B7H15_13390*) and *E. faecalis* strain OG1RF (*OG1RF_RS12620*). Data are plotted relative to vehicle-treated controls. Bars represent the mean and standard deviation (SD) of ≥ 3 biological replicates with ≥ 2 technical replicates each. Statistical significance was determined by one-way ANOVA and *p*-values are shown.

The transcriptional regulators Zur and AdcR, bind zinc in a zinc-sufficient environment and repress the transcription of genes required for zinc uptake, storage, and mobilization. Zinc deficiency relieves the repression exerted by Zur/AdcR and induces the expression of target genes (31–33). In *S. pyogenes* and *S. agalactiae*, the AdcR binding motif is located upstream of *zinP*, whereas in *S. aureus* and *Enterococcus faecalis*, the *zinP* gene is preceded by the Zur binding motif, suggesting likely regulation by cellular zinc levels (Fig. 1B). In *S. pyogenes*, *S. agalactiae*, and *S. aureus*, the *zinP* gene is not located within any obvious multigene operons. In contrast, in *E. faecalis*, *zinP* is found within a predicted operon that contains other genes necessary for zinc homeostasis: *rpsN*, *rpmG*, *yejR* and *adcAII* (34).

The presence of AdcR/Zur binding motifs upstream of *zinP* suggests that this region plays an important role in zinc homeostasis or, at the very least, that it is regulated in a zinc-dependent manner. To test this hypothesis, we treated *S. pyogenes*, S*. agalactiae*, *E. faecalis*, and *S. aureus* cells with the transition metal chelator *N,N,N′,N′*-tetrakis(2-pyridinylmethyl)-1,2-ethanediamine (TPEN) (35), or with TPEN in combination with an excess of Zn^2+^. The expression of *zinP* was determined by qRT-PCR and compared to that of the housekeeping gene *gyrA* in all species (Fig. 1C). Treatment of all species with TPEN resulted in a significant increase in the transcription of *zinP* compared to the vehicle-treated control group, whereas the addition of excess zinc in combination with TPEN led to expression levels similar to those of the vehicle-treated control group. Our results demonstrate that *zinP* homologs present in several pathogenic species are under transcriptional control of the zinc-dependent repressors and are induced under zinc-deficient conditions.

### The small protein ZinP of *S. pyogenes* is regulated by AdcR

We further characterized expression and regulation of *zinP* in *S. pyogenes*. In this species, the ZinS transcript is approximately 226 nt long, encodes the small protein ZinP of 38 amino acids, and is preceded by a putative AdcR box (Fig. 2A). The amino acid sequence of ZinP is identical across *S. pyogenes* and *S. agalactiae.* We deleted the *zinP* gene, including its promoter (Δ*zinP*), and then complemented this deletion using an integrative vector (36) carrying the ZinS transcript encoding the *zinP* allele with a C-terminal 6x-His tag under the control of its native promoter (Δ*zinP + zinP*). We also complemented the deletion with ZinS in which the start codon was mutated to disrupt the *zinP* translation (Δ*zinP* + *zinP_start_*).

**Figure 2.**
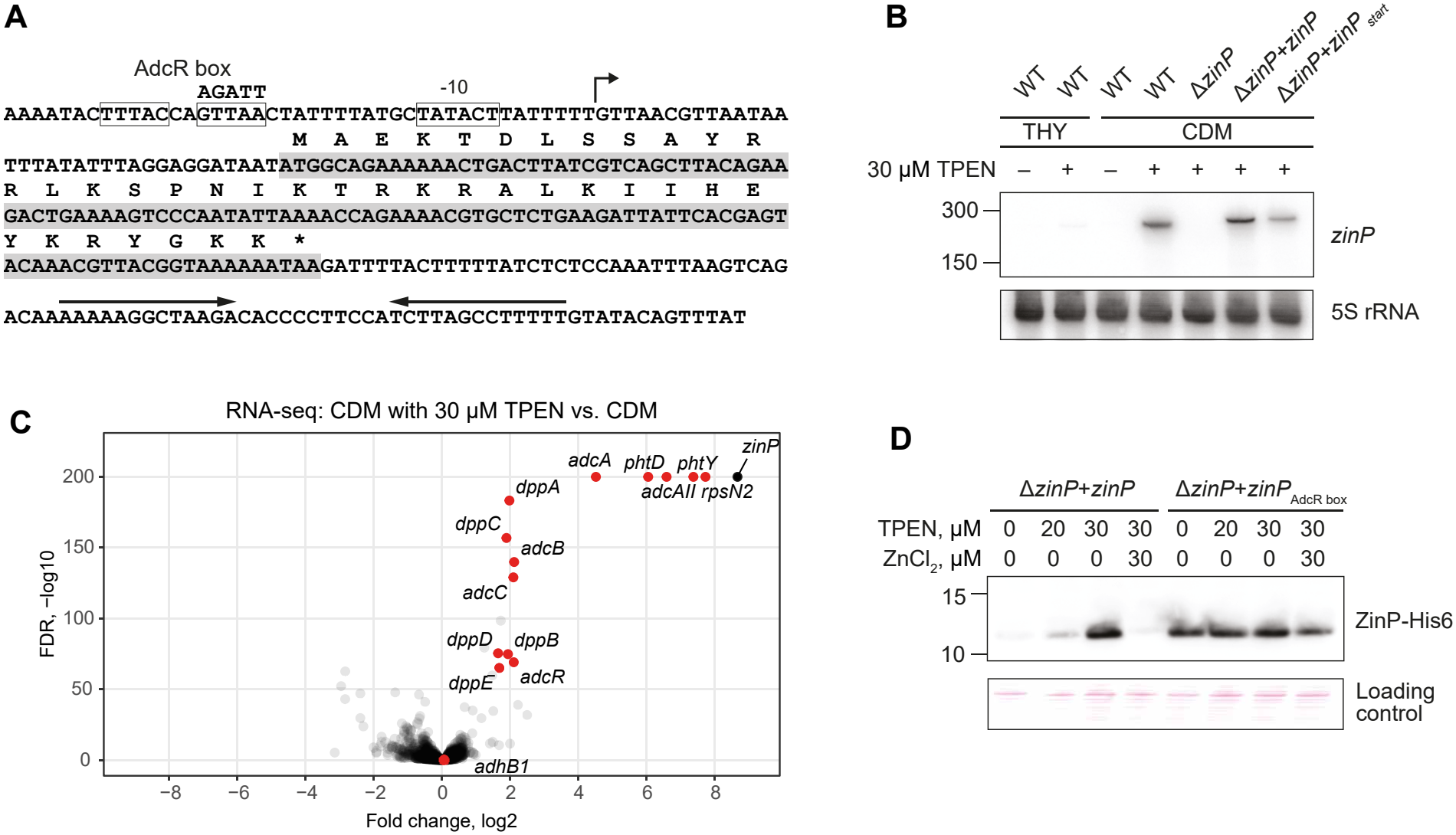
Expression and regulation of *zinP* in *S. pyogenes*. **(A)** Schematics of the *zinP* locus. The mutated AdcR box and the −10 region are indicated by boxes. The coding sequence is shown in grey and the ZinP amino acids are displayed above it. The transcription start site and the intrinsic terminator are indicated by arrows. **(B)** Expression of *zinP* mRNA in *S. pyogenes* strain SF370. The *S. pyogenes* WT and mutant strains were grown until the mid-exponential growth phase in THY and CDM with and without 30 µM TPEN supplementation. RNA was isolated and analyzed by northern blotting with an oligonucleotide complementary to *zinP* mRNA. 5S rRNA served as a loading control. The experiment was performed in three biological replicates with similar results. **(C)** Volcano plot showing the effect of TPEN on *S. pyogenes* gene expression. Bacteria were grown in CDM and CDM with 30 µM TPEN until the mid-exponential growth phase. Gene expression was assessed by RNA-seq. Genes belonging to the AdcR regulon (82) are highlighted in red. Samples were collected in three biological replicates. **(D)** Expression of ZinP with the native promoter and the promoter with mutated AdcR box. The *S. pyogenes* strains were grown in CDM supplemented with the indicated amounts of TPEN and ZnCl_2_ until the mid-exponential growth phase. Cell lysates were analyzed by western blotting with the 6x-His Tag antibodies. Equal loading was confirmed by Ponceau staining of the membrane. The experiment was performed in three biological replicates with similar results.

To induce zinc deficiency, we grew *S. pyogenes* in THY medium and in a chemically defined medium (CDM) supplemented with 30 µM TPEN. This concentration of the metal chelator moderately decreased the growth rate of *S. pyogenes* (SI Appendix, Fig. S3) and was considered optimal for the subsequent experiments. Northern blot analysis confirmed the length of the *zinP* mRNA and showed that it is strongly induced by TPEN in CDM and slightly induced in THY medium (Fig. 2B). The wild type (WT) and the complemented strains expressed similar levels of *zinP* mRNA. The level of *zinP* mRNA with the mutated start-codon was slightly decreased, probably because of increased degradation in the absence of translation. RNA-seq results also confirmed the induction of *zinP* by TPEN. Interestingly, *zinP* showed the highest level of induction among the genes of the AdcR regulon under chelation conditions (Fig. 2C, Dataset S1 and S2). We used western blot analysis to confirm the induction of the protein ZinP under zinc-deficient conditions and to demonstrate that mutation of the AdcR box results in constitutive expression of ZinP, independent of the supplementation of zinc chelator (Fig. 2D).

Subsequently, we sought to characterize the phenotype of the *zinP* deletion in *S. pyogenes*. The Δ*zinP* strain grew normally in both THY medium and CDM supplemented with 30 µM TPEN (SI Appendix, Fig. S4). We performed RNA-seq on the *zinP* mutants during the exponential growth phase in CDM with TPEN to assess transcriptional changes under zinc-limiting conditions. Although several genes exhibited differential expression in the Δ*zinP* strain compared to the WT, their expression was not restored to WT levels upon *zinP* complementation (SI Appendix, Fig. S5). These results suggest that the observed transcriptional changes do not depend directly on ZinP. Together, our results indicate that ZinP is a small protein regulated by AdcR in *S. pyogenes*. Despite its strong transcriptional induction during zinc-limiting conditions, ZinP appears to play a minor role in growth under the conditions tested.

### ZinP interacts with the ribosome at the same site as bL36

ZinP is a small protein of 4.6 kDa with a pI of 10.60 in *S. pyogenes*. These characteristics are reminiscent of those of ribosomal proteins, most of which are short and basically charged. We therefore studied the association of ZinP with ribosomes in the Δ*zinP* + *zinP* strain grown under zinc-deficient conditions using sucrose density gradient fractionation. The protein showed strong association with the 50S and 70S ribosome particles, suggesting that ZinP interacts with the 50S ribosomal subunit (Fig. 3A). ZinP also associated with polysomes, suggesting that ZinP-containing ribosomes are actively engaged in translation. Interestingly, ZinP was not detected in the low-molecular-weight fractions, indicating that the protein binds the ribosome quantitatively and exists in the unbound form only for a limited time.

**Figure 3.**
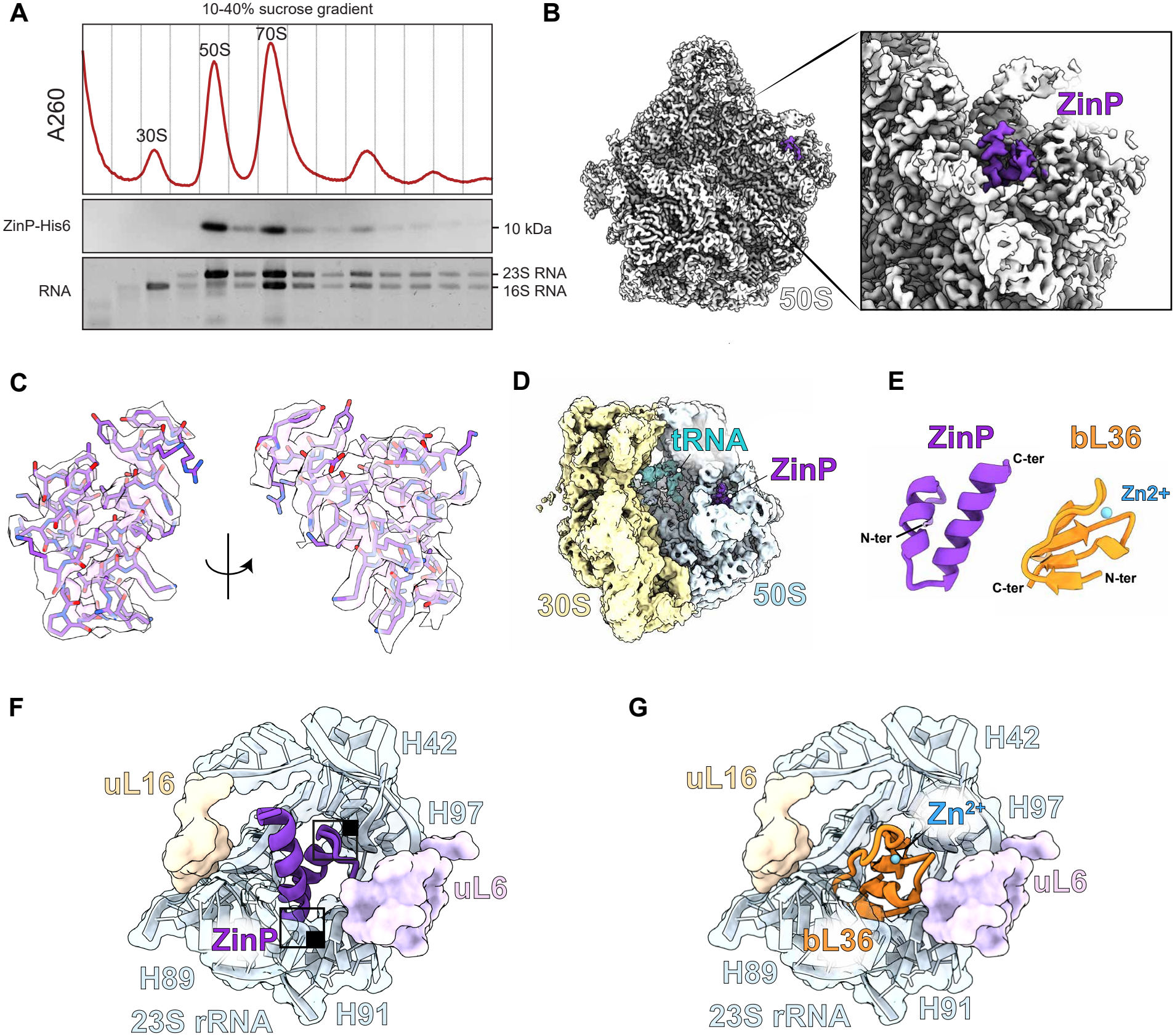
Interaction of ZinP with the ribosome. **(A)** ZinP association with ribosomal subunits. Ribosomes from the Δ*zinP* + *zinP* strain were resolved on a 10-40% sucrose gradient and fractions were collected. Proteins were precipitated from the fractions and analyzed by western blotting with the 6x-His Tag antibodies. RNA was isolated in parallel and resolved on the agarose gel. **(B)** Cryo-EM reconstruction of the large ribosomal subunit from ZinP pull-down at 2.6 Å global resolution. Zoom-in shows binding site of ZinP (purple). **(C)** Fitted atomic model of ZinP residues 3-35 in local cryo-EM density map in two orientations. **(D)** Cryo-EM reconstruction of 70S ribosome subclass, showing simultaneous presence of a tRNA in the P-site and ZinP. **(E)** Comparison of atomic models of ZinP (purple) and bL36 (orange). N- and C-termini of both proteins are labelled. **(F, G)** Close-up shows positioning of ZinP (F) and bL36 (G) within a binding pocket formed by 23S rRNA helices H42, H89, H91 and H97 and ribosomal proteins uL6 and uL16.

To determine the structure of ribosome-bound ZinP, we created a strain in which a 3x FLAG-tag was inserted at the C-terminus of ZinP. We grew this strain under zinc-limiting conditions and performed an affinity pull-down of ribosomes from *S. pyogenes* extracts. The isolated ribosomal particles were subjected to single-particle cryogenic electron microscopy analysis (cryo-EM). Multi-particle refinement and sorting using 3D variability analysis (37, 38) allowed for the assignment of the particles (SI Appendix, Fig. S6 and SI Appendix, Fig. S7), the majority of which were mature 50S subunits (∼78% of particles), along with 70S ribosomes (∼22% of the particles).

An initial inspection of the 50S subunit reconstruction revealed a distinct density at the position typically occupied by the ribosomal protein bL36, displaying a shape inconsistent with the canonical bL36 fold (Fig. 3B). High-resolution refinement and placement of the atomic model confirmed that this density corresponds to ZinP rather than bL36 (Fig. 3C). The near-atomic resolution of 2.6 Å of the resulting consensus map allowed for unambiguous assignment of residues 3–35 of ZinP, including modeling of side-chain densities. Further analysis of the identified 70S ribosome particles demonstrated a well-defined density for ZinP in the presence of P-site tRNA and mRNA, suggesting that ZinP permits active translation of ribosomes under zinc-limiting conditions (Fig. 3D).

Notably, ZinP adopts a fold that differs substantially from that of bL36 (Fig. 3E). Although zinc-independent paralogs of bL36 have been identified, these variants retain the canonical β-sheet–rich architecture of the protein (SI Appendix, Fig. S8). In contrast, ZinP forms a two-alpha helix bundle connected by a proline-induced kink, whereas bL36 consists of antiparallel β-sheets arranged in a clamshell-like conformation that coordinates a Zn²⁺ ion via three conserved cysteines and one histidine residue.

Despite these structural differences, both ZinP (Fig. 3F) and bL36 (Fig. 3G) occupy a conserved binding site adjacent to the peptidyl transferase center (PTC), where they primarily engage with the 23S ribosomal RNA (rRNA) of the 50S subunit. The binding pocket is formed by helices H42, H89, H91, and H97 of the 23S rRNA and lies in close proximity to the ribosomal proteins uL6 and uL16. Interestingly, despite their differing topologies, both proteins exhibit comparable interface extents, with a comparable buried surface area (1,285 Å² for bL36 and 1,143 Å² for ZinP). These findings suggest that, despite divergent structure and the lack of sequence homology, ZinP may serve as a functional substitute for bL36 under zinc deficiency.

### Expression of ZinP during zinc deficiency affects the stability of bL36

In *S. pyogenes* and *S. agalactiae*, the canonical bL36 protein contains a zinc-binding motif. Given that ZinP occupies the bL36 binding site, we asked whether known zinc-independent paralogs of ribosomal proteins might exist in *S. pyogenes* or *S. agalactiae*. Therefore, we searched the genomes for homologs of C+ ribosomal proteins (containing a zinc ribbon) and their C− counterparts (lacking a zinc ribbon). Both species possess the C+ versions of bL33, bL36 and uS14, as well as the C− versions of uS14 and bL33 (Fig. 4A). However, we were unable to find a C− version of bL36 in either species. This further substantiates that ZinP serves as the sole functional substitute of bL36 in *S. pyogenes* and *S. agalactiae*.

**Figure 4.**
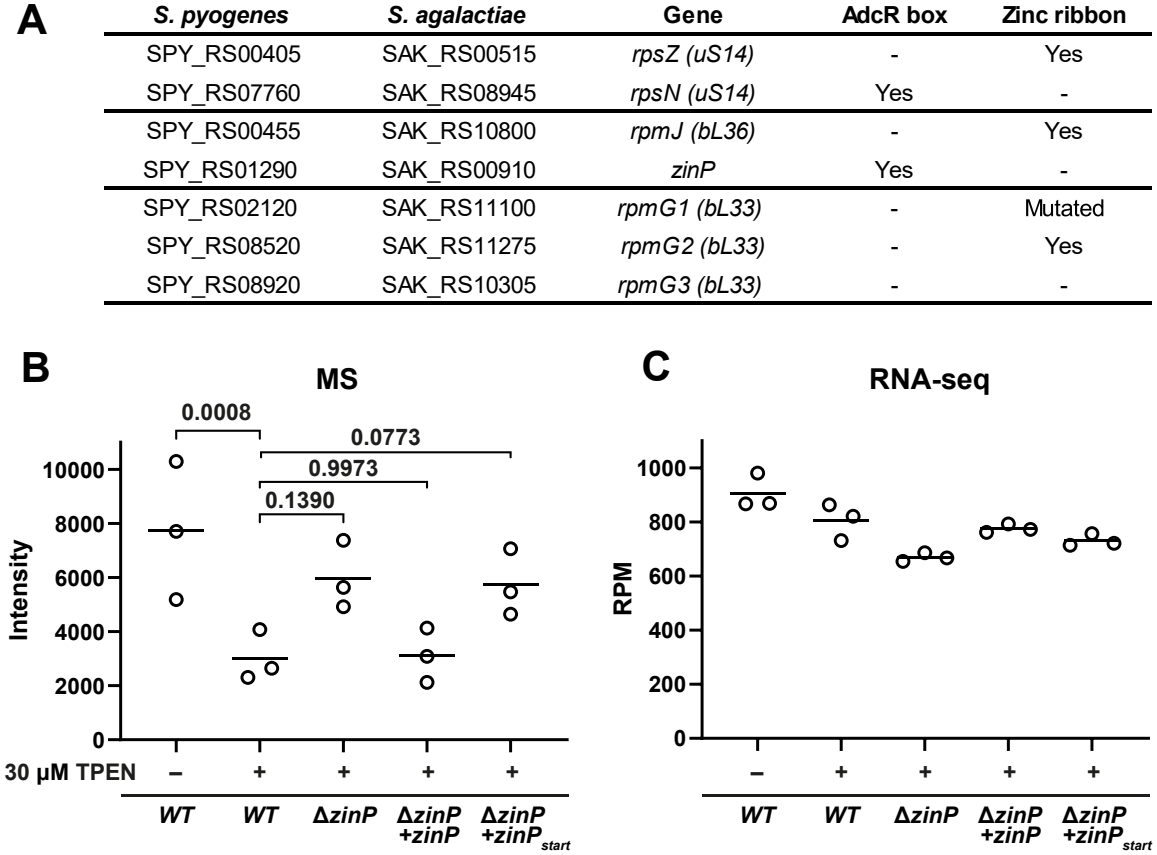
Expression of bL36 during zinc limitation. **(A)** *S. pyogenes* and *S. agalactiae* ribosomal proteins involved in zinc metabolism. **(B)** Levels of the bL36 protein measured by quantitative MS. The indicated strains were grown in CDM to mid-exponential growth phase. The experiment was performed in three biological replicates and for each sample the mean of three measurements is shown as a bar. The expression of bL36 was compared between the WT strain grown with addition of 30 µM TPEN and the other four samples using MSstats software (79). The *p*-values adjusted for multiple testing are provided. **(C)** Levels of *rpmJ* mRNA measured by RNA-seq. RNA was isolated from the cultures used for the proteomics experiments. The *rpmJ* mRNA levels are measured in Reads Per Million (RPM). The experiment was performed in three biological replicates and for each sample, the mean of three measurements is shown as a bar.

We used quantitative MS proteomics to analyze the expression of bL36 (encoded by *rpmJ*) during zinc starvation in *S. pyogenes* (Fig. 4B, Dataset S3 and S4). Zinc limitation caused decrease in the bL36 levels in the WT strain. However, in the Δ*zinP* and Δ*zinP* + *zinP_start_* strains, which do not express ZinP, the levels of bL36 were approximately twice as high as in the WT. The levels of *rpmJ* RNA remained unchanged (Fig. 4C and Dataset S2), suggesting that ZinP expression under zinc-deficient conditions negatively affects the level of bL36 protein.

### The ZinP protein is required for the ribosome assembly under zinc-deficient conditions

Zinc depletion induced the formation of ribosomes containing the ZinP protein instead of the Zn^2+^-dependent bL36 protein. This observation raised the question of whether ZinP is required for the assembly of the 50S subunit under zinc-limiting conditions and whether the abundance of bL36-containing ribosomes is consequently reduced. To address this question, we analyzed ribosomes from the WT and Δ*zinP* strains by sucrose density gradient centrifugation and studied the relative amounts of the ribosomal subunits. The resulting profiles displayed distinct peaks for the 50S and 70S subunits; however, a pronounced accumulation of 50S-like particles was observed in the Δ*zinP* strain treated with TPEN (Fig. 5A). This accumulation could reflect either the presence of 50S assembly intermediates (pre-50S) or aberrant 50S subunits.

**Figure 5.**
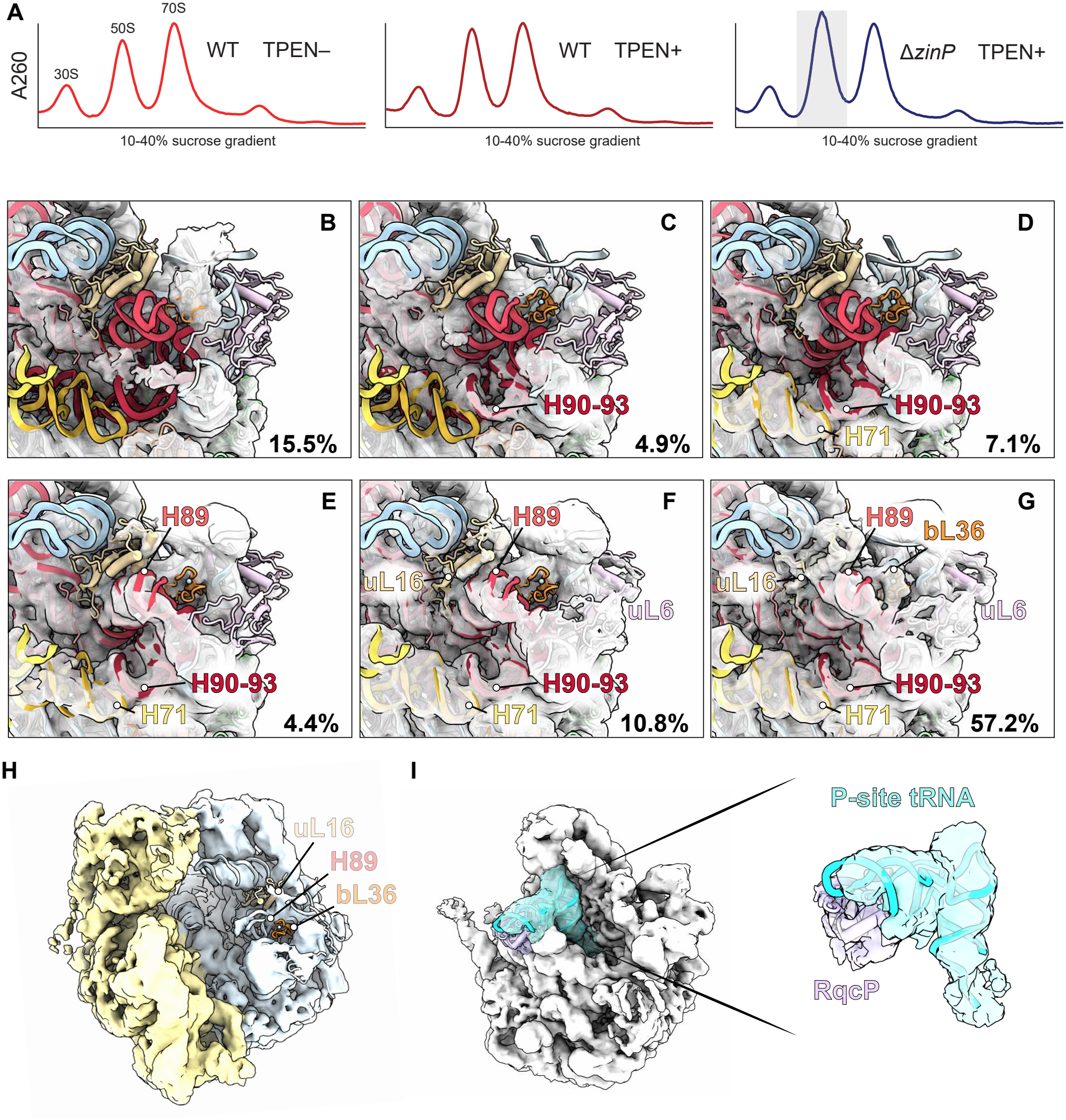
50S subunit from the Δ*zinP* strain during zinc limitation. **(A)** Sucrose gradient profiles of ribosomal subunits from the WT and Δ*zinP* strains grown in CDM or CDM with 30 µM TPEN. The fraction used for cryo-EM analysis is marked with a grey box. The experiment was performed in three biological replicates with similar results. **(B-G)** Principle structural arrangements within the functional core of representative pre-50S subunit states. Close-ups show local coulomb potential map (SI Appendix, Fig. S11) of state 3 (B), state 4 (C), state 6 (D), state 8 (E) state 10 (F) and state 12 (mature 50S, G) at 2.12 Å / pixel. An atomic model of a mature 50S subunit is shown to indicate unstructured regions. The 23S rRNA is colored according to its architectural domains (domain II: light blue, domain IV: yellow, domain V: red). The ribosomal protein uL6, uL16 and bL36 are labelled. The presence of a specific feature is indicated by feature labels. **(H)** Cryo-EM reconstruction of an identified 70S ribosome. The 50S subunit is shown in light blue, while the 30S subunit is shown in yellow. The absence of late uL16, bL36 and H89 of the 23S rRNA is indicated by transparent labels. **(I)** Cryo-EM reconstruction of a 50S subclass, showing a tRNA (cyan) in the P-site of the subunit and the ribosomal rescue factor RqcP (purple). Zoom-in shows local fit of tRNA and RqcP.

To characterize these particles in greater detail, the sucrose gradient fraction corresponding to the 50S peak in the Δ*zinP* strain with TPEN was subjected to single-particle cryo-EM (SI Appendix, Fig. S9 and S10). Multiparticle refinement allowed for the identification of a series of precursor states of the 50S subunit (SI Appendix, Fig. S11, states 1–11), representing ∼ 42.8% of all particles, in addition to a dominant population of mature 50S subunits (state 12), accounting for ∼ 57.2% of the particles.

Inspection of the class of mature 50S subunits revealed a well-defined density corresponding to the canonical bL36 protein. High-resolution refinement yielded a reconstruction at 2.4 Å resolution, enabling unambiguous side-chain assignment of bL36 (SI Appendix, Fig. S8H). The local density clearly showed the coordination of Zn^2+^ by three cysteine residues and one histidine residue, consistent with the canonical zinc-binding site (SI Appendix, Fig. S8E). These results demonstrate that fully mature and functional 50S subunits retain the bL36 protein with a coordinated Zn^2+^ ion.

Despite the predominance of mature particles, a substantial fraction of the dataset corresponded to the late-stage pre-50S states. In all precursor states, the structural core of the large subunit – comprising primarily domains I, II, III, and VI of the 23S rRNA – was already formed. The main differences between the states were associated with the maturation of the central protuberance and rRNA helices that contribute to the functional A, P, and E sites. In particular, the functional core of the large subunit, formed by H71, H89–H93, and the ribosomal proteins uL6, uL16, and bL36, remained incompletely assembled (Fig. 5B-G). Sequential maturation was observed for H90–H93 (Fig. 5C), followed by H71 (Fig. 5D), H89 (Fig. 5E), and finally uL6 and uL16 (Fig. 5F) as well as bL36 in the mature 50S subunit (Fig. 5G). Notably, bL36 was absent from all identified precursor states. Furthermore, the local density corresponding to uL16 was comparatively weak and heterogeneous. These observations suggest that efficient incorporation of uL16 is impaired in the absence of bL36 (39, 40).

Unexpectedly, we identified a small subpopulation of 70S ribosomes that lacked uL16 and bL36 and exhibited an incompletely stabilized H89, indicating that immature 50S assembly intermediates can nevertheless associate with 30S subunits (Fig. 5H). Furthermore, focused classification of the population of mature 50S subunits revealed a well-defined density within and adjacent to the P site, which could be assigned to a tRNA and the ribosome rescue factor RqcP (Fig. 5I). The presence of these factors suggests increased translational stress in Δ*zinP* cells under zinc deprivation.

Together, these data demonstrate that the *zinP* deletion impairs the maturation of the 50S subunit under zinc-limiting conditions, leading to the accumulation of late-stage assembly intermediates. The mature ribosomes that are produced retain the canonical bL36 protein with a coordinated Zn^2+^ ion, demonstrating that cells preserve a population of fully assembled ribosomes containing bL36, even under zinc scarcity.

### The role of ZinP in bacterial-host interactions

ZinP has been indicated to play an important role in host interactions across diverse pathogens based on *in vivo* RNA sequencing and transposon sequencing screens (24–28, 41–43), and we have shown the significance of metal homeostasis for vaginal persistence and systemic infection by *S. pyogenes* and S*. agalactiae* (25, 43–45). To determine the specific contribution of ZinP to vaginal colonization and persistence, C57BL/6 mice were synchronized with 17β-estradiol and colonized intravaginally with either WT or a Δ*zinP* strain of *S. agalactiae*. The bacterial burden enumerated from daily vaginal swabs revealed slight but nonsignificant differences in luminal persistence when comparing WT and Δ*zinP* strains; however, bacterial burdens sampled from reproductive tissues, including vagina, cervix, and uterus, revealed significant fitness defects in tissue invasion of the Δ*zinP* strain compared to WT (Fig. 6A). In mice co-colonized with *E. faecalis* OG1RF WT and a *zinP::tn* mutant, we observed a trend towards decreased fitness in vaginal persistence in the insertion mutant compared to WT, and the *zinP::tn* mutant was significantly outcompeted by WT *E. faecalis* in all reproductive tissues harvested on day 4 post-colonization (SI Appendix, Fig. S12A), suggesting the importance of ZinP for reproductive tract colonization and invasion is conserved across multiple Gram-positive pathogens. Interestingly, mutants of *zinP*, in both *S. pyogenes* and *S. aureus*, did not show significant fitness defects in vaginal colonization (SI Appendix, Fig. S12B-C).

**Figure 6.**
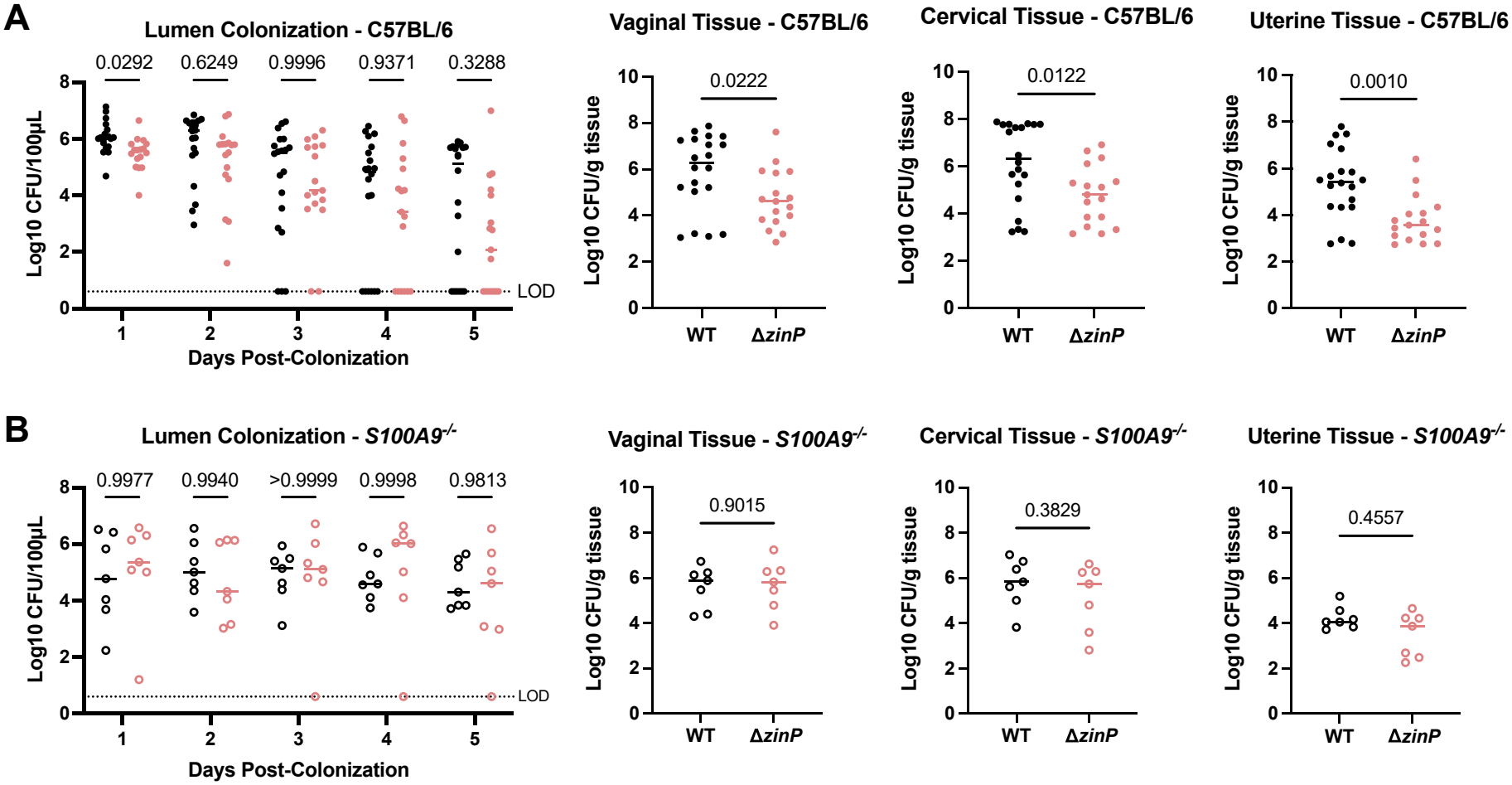
Effect of *zinP* deletion on *S. agalactiae* colonization. **(A)** Bacterial burdens of *S. agalactiae* wild-type (WT, black circles) and Δ*zinP* mutant (red circles) strains quantified across a 5-day time course for vaginal lumen colonization and at harvest within reproductive tissues, including vaginal, cervical, and uterine tissues. **(B)** *S. agalactiae* colonization dynamics and tissue burdens using calprotectin-deficient (*S100A9^−/−^*) mouse model. Horizontal dashed lines represent the limit of detection (LOD). Each data point represents an individual biological replicate ((A) n = 20 C57BL/6 mice infected with WT, n = 17 C57BL/6 mice infected with Δ*zinP S. agalactiae*; (B) n = 7 *S100A9^−/−^* mice infected with WT, n = 7 *S100A9^−/−^* mice infected with Δ*zinP S. agalactiae*). Statistical analyses comparing tissue burdens were conducted using Mann-Whitney nonparametric tests and daily vaginal burdens were analyzed by two-way ANOVA with Šídák multiple comparisons test. Statistical significance is indicated with *p*-values.

To determine the impact of host calprotectin-mediated zinc chelation on the colonization of the WT and *zinP* mutant strains of *S. agalactiae*, we colonized *S100A9^−/−^* mice with WT or the Δ*zinP* strain. We observed a complete restoration of fitness in the Δ*zinP* mutant strain, with no significant differences observed between the mutant and WT strains in vaginal colonization or tissue invasion (Fig. 6B). These data suggest that expression of ZinP in the reproductive tract may contribute specifically to survival in the presence of calprotectin-mediated nutritional immunity.

To investigate the contribution of ZinP to systemic infection in *S. agalactiae*, WT C57BL/6 mice were challenged retro-orbitally with either WT or the Δ*zinP* mutant strains. At 72 h post-infection, the animals were humanely euthanized, and blood and systemic tissues were harvested and plated for bacterial burden. Animals challenged with WT bacteria had detectable *S. agalactiae* in all tissues, and all but one animal had viable bacteria in the blood (Fig. 7A). In contrast, recovered bacterial counts were near or below the limit of detection for nearly all animals challenged with the Δ*zinP* mutant strain (Fig. 7A), amounting to a mean fitness defect of 4-4.5 log CFU compared to CFU recovered from animals challenged with WT *S. agalactiae*. Bacterial burden recovered from the tissues of *S100A9^−/−^* mice recapitulated what was observed in WT C57BL/6 mice (Fig. 7B), suggesting that, while the loss of calprotectin was sufficient to restore Δ*zinP* fitness in the vaginal tract, the host pressures exerted during systemic infection prove insurmountable for the Δ*zinP* mutant strain. It is interesting to note that we did not observe similar fitness defects in mice systemically challenged with *S. pyogenes* WT or the Δ*zinP* mutant strain (SI Appendix, Fig. S13).

**Figure 7.**
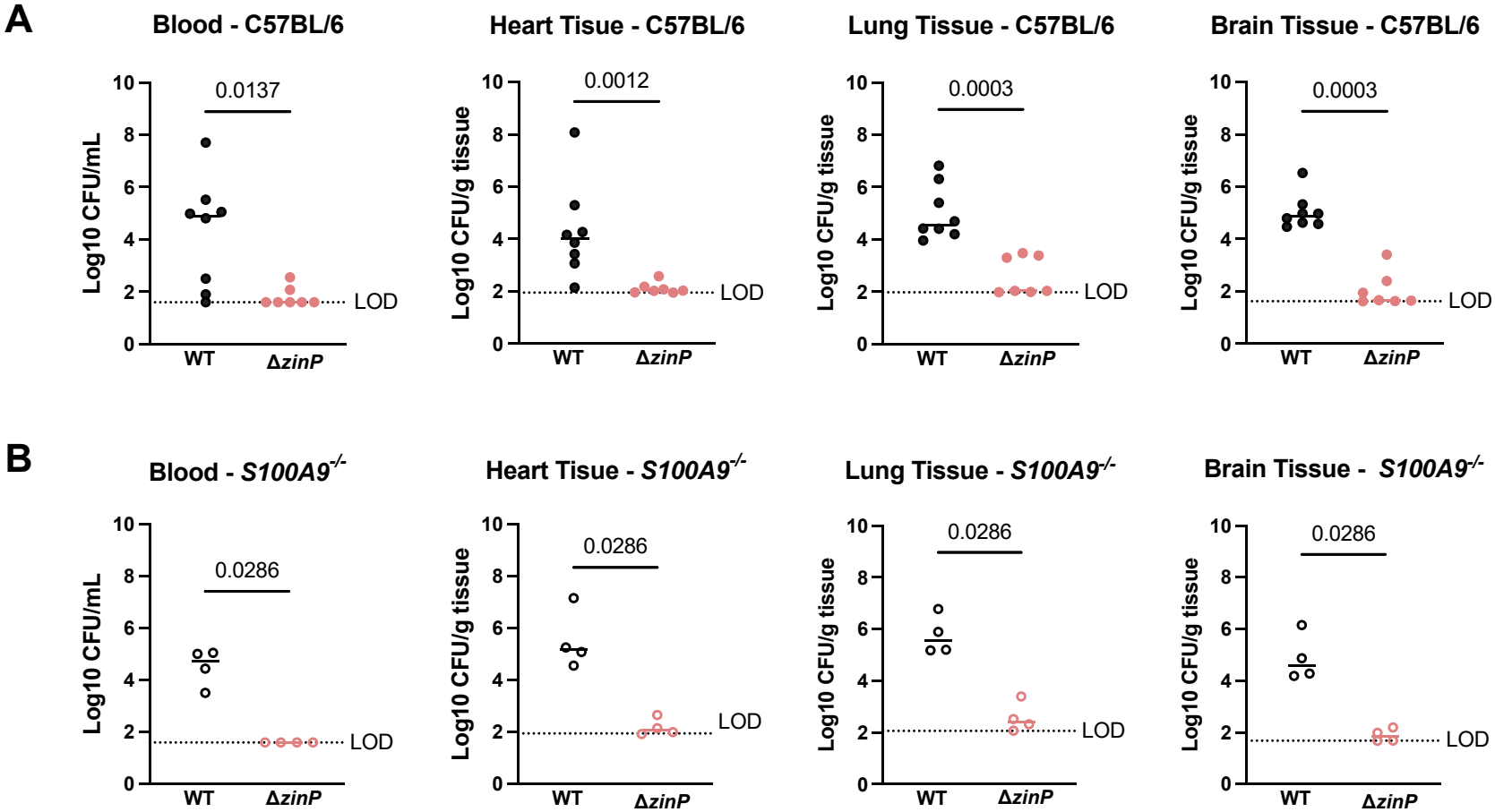
Effect of *zinP* deletion on *S. agalactiae* systemic infection. **(A)** Bacterial burdens of *S. agalactiae* WT and Δ*zinP* mutant strains following systemic retro-orbital infection in the blood, heart, lung and brain tissue. **(B)** Bacterial burdens following systemic retro-orbital infection in the *S100A9^−/−^* mice. Horizontal dashed lines represent the limit of detection (LOD). Each data point represents an individual biological replicate ((A) n = 8 C57BL/6 mice infected with WT, n = 7 C57BL/6 mice infected with Δ*zinP S. agalactiae*; (B) n = 4 *S100A9^−/−^* mice infected with WT, n = 4 *S100A9^−/−^* mice infected with Δ*zinP S. agalactiae*). Statistical analyses comparing tissue burdens were conducted using Mann-Whitney nonparametric tests and daily vaginal burdens were analyzed by two-way ANOVA with Šídák multiple comparisons test. Statistical significance is indicated with *p*-values.

## Discussion

In this study, we comprehensively characterized the small protein ZinP, encoded within a conserved predicted small RNA, ZinS (RsaX20). We elucidated the function of ZinP and studied its role in host colonization and virulence of important human pathogens.

Expression of ZinP is regulated by zinc limitation through Zur or AdcR and is strongly induced under zinc-limiting conditions. Our study demonstrates that ZinP acts as a functional analog of the ribosomal protein bL36, for which the non-zinc binding (C−) homologs do not exist in many bacteria. Although ZinP adopts a structure entirely distinct from that of bL36 and its zinc-independent paralog, it engages a remarkably similar set of contact sites within the ribosome (Fig. 3F and 3G). Both proteins bind to the junctions of the neighboring 23S rRNA helices H42, H89, H91, and H97, thereby potentially stabilizing the proper assembly and positioning of the ribosomal RNA in this region (SI Appendix, Fig. S8I). bL36 forms extensive interactions with the 23S rRNA and is not readily exchanged after ribosome assembly (46). Consequently, the most plausible scenario is that, during zinc limitation, ZinP is incorporated into newly assembled ribosomes in place of bL36.

During ribosome biogenesis, the bL36 protein is incorporated during the late stages of 50S subunit assembly. The incorporation of bL36 serves as a quality control checkpoint: the simultaneous presence of both uL16 and bL36 on the maturing pre-50S subunit signals the proper configuration of the functional core and activates the GTPase ObgE to finalize the assembly of the 50S subunit (47). Consistent with this, the absence of bL36 leads to an accumulation of the 50S subunit assembly intermediates in *E. coli* (16).

We observed that, under zinc-limiting conditions, the Δ*zinP* mutant accumulates late-stage 50S subunit precursors that have a partially unstructured active site. These precursors lack not only bL36, but also uL16, which is consistent with previous observations that these proteins are incorporated simultaneously during ribosome assembly (40). As a result, rRNA elements such as H89 remain unstructured, linking the loss of ZinP to a substantial attenuation of 50S subunit assembly, as well as the potential production of inactive subunits. We propose that, under zinc-deficient conditions, the newly synthesized bL36 protein fails to acquire the zinc ion, which prevents its proper folding and incorporation into assembling ribosomes. The ZinP protein, whose expression is up-regulated under these conditions, then functions as a fail-safe factor that rescues ribosome biogenesis when zinc availability limits the assembly of bL36. During the growth in zinc-limiting conditions induced by addition of TPEN, the majority of mature 50S subunits still contained zinc-bound bL36 protein. This observation suggests that cells are able to maintain a pool of functional bL36, at least for a certain period of time, even under zinc deprivation.

Quantitative proteomics revealed that ZinP induction was accompanied by a decrease in cellular levels of bL36. We therefore propose that ZinP competes with bL36 for incorporation into newly assembling ribosomes. This would increase the cellular pool of free bL36, allowing it to be degraded and release its bound zinc ion. Such a mechanism would not only sustain ribosome assembly but would also contribute to zinc sparing under metal-limiting conditions.

Recently, it was demonstrated that the zinc-independent ribosomal protein uS14 (C−) is essential for the survival of *S. pyogenes* under zinc deprivation (48). In contrast, deletion of *zinP* did not cause a growth defect under the zinc-deficient conditions tested. This difference may reflect the distinct roles of the corresponding ribosomal proteins during assembly. The uS14 protein is required during the early stages of 30S subunit biogenesis (12), whereas the bL36 protein functions at a late stage of 50S subunit maturation, making the loss of ZinP less detrimental to the ribosome biosynthesis.

Murine models of vaginal colonization and systemic infection have confirmed the importance of ZinP in response to zinc limitation *in vivo* in several Gram-positive pathogens. Deletion of *zinP* in *S. agalactiae* and *E. faecalis* specifically resulted in a fitness defect during vaginal persistence and reproductive tissue invasion (Fig. 6 and SI Appendix, Fig. S12A). For *S. agalactiae*, this defect was dependent on host metal restriction, since the fitness of the *S. agalactiae* Δ*zinP* strain was restored to WT levels in *S100A9^−/−^* animals lacking the nutritional immune effector molecule calprotectin. Similar phenotypes have been described in *S. agalactiae* lacking the three primary zinc-binding proteins, AdcA, AdcAII, and Lmb, whereby the mutant (Δ*adcA* Δ*adcAII* Δ*lmb*) fitness was decreased during challenge of WT animals but was comparable to WT *S. agalactiae* in calprotectin-deficient animals (45). In systemic challenge, the *S. agalactiae* Δ*zinP* strain was unable to cause disease, and contrary to what was observed in the reproductive tract, challenge of *S100A9^−/−^* animals did not restore the fitness of the *ΔzinP* strain, suggesting that the stress experienced during systemic infection is too harsh for the Δ*zinP* strain to survive, even in the absence of calprotectin. It is interesting to note that, despite sharing an identical ZinP sequence with *S. agalactiae*, the deletion of *zinP* in *S. pyogenes* had no significant impact on fitness in a systemic infection model, and resulted in a slight increase in uterine invasion (SI Appendix, Fig. S12C and S13). Although distinct from the phenotypes observed in *S. agalactiae* and *E. faecalis*, zinc limitation has been shown to promote invasion in other streptococci and may be due in part to dysregulation of capsule biosynthesis (49–51).

A recent study by Charbonnier *et al.* investigated RsaX20 (named ZinS) in *S. aureus* from the perspective of its RNA function. The ZinS transcript base-pairs with *adh* mRNA, encoding zinc-dependent alcohol dehydrogenase, and inhibits its translation (23). These results suggest that, at least in *S. aureus*, RsaX20 contributes to zinc homeostasis through both its encoded protein and its regulatory RNA activity; consequently, the ZinS transcript likely represents a dual-function RNA (52, 53). The question of whether *zinP* mRNA functions as a regulatory RNA in streptococci and other genera remains open.

Together, this work describes a mechanism of zinc homeostasis that is conserved across several Gram-positive pathogens. The small protein ZinP is induced during limitation and acts as a functional analog of the ribosomal protein bL36, thereby enabling the late stages of ribosome assembly. Furthermore, we show that this mechanism, although it does not have the same effect in all organisms, is critical for the *S. agalactiae* response against host-mediated metal stress during colonization of the reproductive tract and is essential for the onset of systemic infection. This work presents fundamental insights into how metal storage and trafficking influence pathogenesis in streptococci and enterococci.

## Materials and Methods

### Search and analysis of ZinP homologs

A list of species containing ZinP (RsaX20) homologs (PF28144) was retrieved from the InterPro database (54). Phylogenetic tree of the class Bacilli was generated using phyloT (https://phylot.biobyte.de) based on NCBI taxonomy (April 2026) (55). The tree was visualized using the Interactive Tree of Life (iTOL) v6 (56) and the genera containing RsaX20 homologs were indicated. The alignment of ZinP sequences from different species was performed using Clustal Omega (57) and visualized using the ESPript (version 3.2) server (58). The gene neighborhood analysis was performed using the *fast.genomics* webserver (April 2026 release) (59).

### Bacterial growth and mutagenesis

The bacterial isolates used in this study (*S. pyogenes* strains SF370 and NZ131, *S. agalactiae* strain A909, *E. faecalis* strain OG1RF, and *S. aureus* strain JE2) were cultured in either Todd Hewitt broth supplemented with 2% (w/v) Yeast extract (THY) or chemically defined medium (CDM) (60) and grown statically at 37°C and 5% CO_2_. Zinc deficiency was induced by supplementing the media with N,N,N′,N′-tetrakis(2-pyridinylmethyl)-1,2-ethanediamine (TPEN) at the indicated concentrations.

Deletion of *zinP* (*spy_rs01290*) in *S. pyogenes* was performed using the Cre-Lox recombination (61). The regions upstream and downstream of *zinP* were amplified from *S. pyogenes* genomic DNA using the primers listed in SI Appendix, Table S1. The lox71-ermAM/B-lox66 cassette was amplified and spliced with the fragments by overlap extension PCR. The Gibson Assembly Cloning Kit (New England Biolabs) was used to clone the resulting PCR product into the pSEVA141 backbone (62) that was linearized by PCR. The resulting plasmid contained the lox71-*ermAM/B*-lox66 cassette flanked by the genome loci located up- and downstream of *zinP* (SI Appendix, Table S2). The plasmid was introduced into *S. pyogenes* by electroporation. To prepare electrocompetent *S. pyogenes* cells, cultures were grown in THY supplemented with 250 mM sucrose until the mid-exponential growth phase. The cells were washed with 0.5 M sucrose and resuspended in 0.5 M sucrose and 20% glycerol. The plasmid for gene deletion was digested with Cfr42I (Thermo Fisher Scientific) and introduced into *S. pyogenes* by electroporation with a 1.8 kV, 400 Ω and 25 µF pulse. The cells were grown on Trypticase soy agar (BD Difco) (TSA) plates supplemented with 2.5 µg/mL erythromycin, and an individual colony was restreaked onto a fresh erythromycin plate. One of the colonies was grown in fresh THY and a glycerol stock was prepared from the culture. The erythromycin resistance cassette was removed by introducing the plasmid pEC455 encoding the Cre recombinase (63) into the created strain intermediate. Electrocompetent cells were prepared from the mid-exponential culture, washed with water and resuspended in 20% glycerol. The cells were transformed with pEC455 and plated on TSA with 250 µg/mL kanamycin. An individual colony was inoculated into THY and grown for 24 h to select for pEC455 plasmid loss. The culture was streaked on TSA plates without antibiotics and allowed to grow overnight. An individual colony was grown in THY and glycerol stock of the Δ*zinP* strain (SI Appendix, Table S3) was prepared.

In order to complement the gene deletion, we introduced *zinP* into the *S. pyogenes* genome using the integrative vector p7INT (36). The *zinP* locus including the small RNA ZinS and its native promoter was amplified and cloned into the PCR-amplified p7INT using the Gibson Assembly Cloning Kit (New England Biolabs). The 6x His-Tag and 3x FLAG-Tag sequences were introduced to the C-terminus of *zinP* by the whole-plasmid PCR followed by circularization with the KLD Enzyme Mix (New England Biolabs). The mutations to the AdcR box and the start codon were also introduced by the whole-plasmid PCR with the respective primers followed by circularization with the KLD Enzyme Mix. The resulting p7INT derivatives (SI Appendix, Table S2) were introduced into the Δ*zinP* strain by electroporation and the cells were plated on TSA plates with 2.5 µg/mL erythromycin. The colonies were restreaked onto the fresh erythromycin plates and incubated for an additional day. The colonies were grown in THY and glycerol stocks were prepared.

For mutagenesis in *S. agalactiae*, the pMBsacB system was employed (64). The mutagenic cassette for replacing part of the *zinP* locus in *S. agalactiae* includes 1,000 bp upstream of the transcription start site and 1,000 bp downstream of the 199th base pair in the *zinS* transcript (leaving the 3′ region of the downstream gene, *sak_0183*), flanked by a chloramphenicol resistance gene, *cat*. This cassette was ordered (Twist Biosciences) and delivered in the pUC19 backbone. Restriction sites (BamHI, NotI) were added to the ends of the ordered sequence for cloning purposes. The plasmid and pMBsacB backbone (64) were digested with BamHI-HF and NotI-HF (New England Biolabs), cleaned, ligated at a 1:3 molar ratio using T4 DNA ligase (New England Biolabs), and transformed into chemically competent DH5*α E. coli*. Cells were plated on Luria Bertani, Miller (LB) medium supplemented with erythromycin at 500 µg/mL and incubated at 30°C for 4 days. Clones were screened using Taq DNA polymerase and the primers T7Prom/M13R. The resulting plasmid, pNF040 (SI Appendix, Table S2), was extracted using the ZymoPURE plasmid miniprep kit (Zymo Research).

Electrocompetent *S. agalactiae* cells were prepared using a sucrose-free method as previously described with modifications (64). *S. agalactiae* cells were grown overnight in THY with 80 mM glycine. The following day, the culture was diluted 1:20 in 100 mL of THY supplemented with 80 mM glycine. Cells were then grown shaking (250 RPM) at 37°C until the OD_600 nm_ reached ∼0.4. Cells were centrifuged at 7,000 g for 10 min at 4°C, and the pellet was resuspended in 40 mL of ice cold 10% glycerol. The resuspension steps were repeated for a total of three washes. The pellet was then resuspended in 3 mL of ice cold 10% glycerol and 50 µL aliquots were frozen at −80°C and subsequently used for electroporation. pNF040 was electroporated into competent *S. agalactiae* with two pulses of 2.5 kV, 400 Ω and 25 µF. Cells were recovered and plated on THY plates supplemented with 150 µg/mL erythromycin and grown overnight at 29°C.

*S. agalactiae* Δ*zinP* (SI Appendix, Table S3) was created following a protocol previously described with modifications (64). Briefly, *S. agalactiae* clones harboring the correct plasmid were grown overnight in THY + 150 µg/mL erythromycin at 29°C. Chromosomal plasmid integration clones were selected for by diluting the 29°C overnight culture 1:100 in fresh THY + 150 µg/mL erythromycin and growing at 37°C for 18 h. Serial dilutions were made and plated on THY + 150 µg/mL erythromycin and grown at 37°C overnight to grow single colony clones. These clones were then grown in THY without erythromycin overnight, and 1:100 dilutions were made in THY + 0.5 M sucrose every day for 3 days to counter-select for double crossovers and plasmid excision. Cultures were then diluted for plating and clones were checked for erythromycin sensitivity. The final *S. agalactiae* mutants were then screened using PCR to check for the correct genotype. The final mutants were sent for whole genome sequencing (Plasmidsaurus) to confirm gene replacement without additional mutations.

### Sample incubation and RNA extraction for qRT-PCR

Following overnight growth in THY broth (plus antibiotics if necessary), cultures of *S. agalactiae, S. pyogenes* (strain NZ131)*, S. aureus,* and *E. faecalis* were diluted 1:20 in fresh THY and grown at 37°C without shaking. Once cultures reached an OD_600 nm_ of 0.4, cells were placed on ice for 15 – 30 min while treatment tubes were being prepared. Treatment tubes were set up as follows. 10 mM TPEN stock was added to plastic tubes at a final concentration of 40 µM TPEN. Ethanol (TPEN vehicle) was added to standardize the volumes. A 10 mM stock of ZnSO_4_ was added at an appropriate volume such that the final concentration of metal ion was 200 µM and 2 mL of bacterial culture were added. Solvent (H_2_O) was added to standardize the volumes. Cells were then placed back at 37°C for 30 min (*S. pyogenes, S. agalactiae,* and *S. aureus*) or 60 min (*E. faecalis*) without shaking. Samples were placed on ice and spun down at 7,000 g for 10 min. The pellet was resuspended in 700 µL Tri-Reagent (Zymo Research) and frozen at −80°C until RNA extraction. RNA was extracted from bacterial pellets using the Direct-zol RNA miniprep kit (Zymo Research) according to the manufacturer’s protocol including six min of bead beating (5 m/s; 1 mm silica beads) with a Bead Ruptor 12 (OMNI International) to lyse cells, and DNase I treatment. Concentrations of the extracted RNA were measured using a Nanodrop One (Thermo Fisher Scientific) and samples were stored at −80°C until use.

### Preparation of cDNA and qRT-PCR

cDNA preparation was completed using the iScript cDNA Synthesis Kit (BioRad) according to the manufacturer’s instructions, using the maximum RNA input. Prepared cDNA was diluted 1:4 in nuclease free water for use. qPCR was performed using 2X Universal SYBR Green Fast qPCR Mix (Abclonal) according to the manufacturer’s instructions with the CFX96 real time PCR system (BioRad). All primers used in qPCR are listed in SI Appendix, Table S1. All samples were run in technical duplicate, and three biological replicates were used to determine final statistics. *gyrA* was used as the reference gene. Relative expression of genes of interest were computed using the 2^^ΔΔCt^ method and statistical analysis was conducted with the CFX Maestro Software (Biorad).

### Northern blotting

*S. pyogenes* SF370 and its derivatives were grown in THY and CDM with or without 30 µM TPEN to mid-exponential growth phase. The cell cultures were mixed with 5 mL of Stop solution (5% phenol in absolute ethanol) and cooled on ice-water bath. The cells were precipitated by centrifugation for 5 min at 4,500 g +4°C and stored at −80°C.

The cell pellets were resuspended in 500 µL of Disruption solution (50 mM Tris-HCl pH 7.6, 10% sucrose, 5 mM EDTA). The bacteria were transferred to the screw-cap 2 mL tubes with 0.1 mm glass beads (Roth) and disrupted on Fastprep-24 5G (MP Biomedicals) using settings for *S. pyogenes* (speed 6.0, time 20 s). Phenol-chloroform extraction was performed with 1 mL of Trizol and 0.2 mL of chloroform and the aqueous phase was collected. One more round of extraction was performed with the equal volume of 1:1 acidic phenol-chloroform mixture and the residual amounts of phenol were removed by chloroform extraction. RNA was precipitated by mixing the aqueous phases with the equal volume of 2-propanol, incubation for 1 h at −20°C and centrifugation for 30 min at 20,000 g +4°C. The pellets were washed with 500 µL of 80% ethanol, dried on the bench and dissolved in 100 µL of mQ water.

10 µg of RNA was mixed with 2x RNA Loading Dye (Thermo Fisher Scientific) and separated on 10% polyacrylamide / 8 M urea gel in 1x TBE buffer. RNA was transferred onto nylon membranes (Hybond N+, GE Healthcare) using the Trans-Blot^®^ SD semi-dry transfer apparatus (Bio-Rad), and running it for 45 min at 25 mA. RNA was crosslinked to the membranes by UV-C irradiation. Oligonucleotide probes (SI Appendix, Table S1) were ^32^P-labeled using T4 Polynucleotide kinase (10 U/µL) (Thermo Fisher Scientific) and gamma-^32^P ATP (Hartmann analytic). The labelled oligonucleotide probes were purified over G-25 columns (GE Healthcare) according to the manufacturer’s instructions and stored at −20°C. Finally, the oligonucleotide probes were denatured by incubation at 95°C for 10 min, diluted in approximately 10 mL of ULTRAhyb Oligo Hybridisation Buffer (Thermo Fisher Scientific), and added to membranes for overnight hybridization at 42°C. On the following day, membranes were washed with prewarmed 5X SSC – 0.1% SDS buffer and then with 1x SSC – 0.1% SDS buffer at 42°C for 15 min, respectively. Washed membranes were incubated on GE Phosphor storage phosphoimager screens (Fujifilm) and Typhoon Fla 9500 (GE Healthcare) was used to visualize the radioactive signals of the screens. The length of small RNA was estimated using radioactively labelled Low Range ssRNA ladder (New England Biolabs), and 5S rRNA served as loading control.

### RNA sequencing

*S. pyogenes* SF370 and its derivatives were grown in 25 mL of CDM or CDM supplemented with 30 µM TPEN to mid-exponential growth phase. The cell cultures were collected and RNA was isolated the same way as for the northern blot analysis. For each sample, 10 µg of RNA were treated with Turbo DNase (Thermo Fisher Scientific) and RNA was purified with RNA Clean & Concentrator-5 kit (Zymo Research) according to the “Total RNA Clean-up” protocol. Ribosomal RNA was depleted with Pan-Bacteria riboPOOL kit (siTOOLs) and RNA was once again purified with RNA Clean & Concentrator-5. 40 ng of RNA of each sample were used to create the libraries using the NEBNext Ultra II Directional RNA Library Prep Kit (New England Biolabs). The libraries were amplified with 10 cycles of PCR and two times purified with the NEBNext Sample Purification Beads to completely remove self-ligated adapters.

Sequencing of the libraries was performed on an AVITI (Element Biosciences) platform in paired-end mode (2 × 150 bp). Raw reads were processed using the *snakemake-bacterial-rnaseq-processing* v2.0.0 workflow (https://github.com/MPUSP/snakemake-bacterial-rnaseq-processing), executed with Snakemake v9.22.0 (65). The workflow consists of the following steps: reads were quality-filtered and adapter-trimmed using *fastp* v0.26.0 with a minimum quality score of 10 and a minimum length of 18 nt. Filtered reads were aligned to the *S. pyogenes* SF370 reference genome (NZ_CP160045.1) (66) using *STAR* v2.7.11b (67) in “end-to-end” and “random-best” alignment modes, allowing up to 10 multi-mapping reads per read. The resulting BAM files were sorted and indexed using *Samtools* v1.23 (68), and PCR duplicates were removed using *UMI-tools* v1.1.6 (69). Gene-level counts for annotated RefSeq genes were generated using *featureCounts* v2.0.6 (70) with the following parameters: minimum overlap of 20% of read length and counting only reads mapping to the largest overlapping feature. Quality control of raw reads and processed outputs was performed using *FastQC* v0.12.1 (71) and *MultiQC* v1.31 (72). Normalized bigwig files were generated using *deepTools* v3.5.6 (73), applying a scale factor based on library size using the exact scaling mode and a bin size of 1 bp.

Differentially expressed genes (DEGs) were identified using the *snakemake-bacterial-rnaseq-deseq* v2.0.0 workflow (https://github.com/MPUSP/snakemake-bacterial-rnaseq-deseq), which implements *DESeq2 v1.46.0* (74). A design formula testing for differential expression between experimental conditions was applied. All experiments included three biological replicates per condition. Genes were considered significantly differentially expressed if they met the following criteria: FDR ≤ 0.05 (Benjamini-Hochberg method (75)) and absolute log₂ fold change ≥ 1. Fold changes were shrunk using the *apeglm* v1.28.0 (76) R package. All computational analysis steps were conducted within a reproducible environment using *Conda* v26.5.2 with *Python* v3.12.13 and *R* v4.4.2.

### Western blotting

*S. pyogenes* strains were grown to mid-exponential phase and cells were collected. The cell pellets were dissolved in NP-T buffer (50 mM Na_2_HPO_4_ pH 8.0, 300 mM NaCl, 0.05% Tween 20), and bacteria were disrupted with 0.1 mm glass beads (Roth) on Fastprep-24 5G (MP Biomedicals). The lysates were cleared by centrifugation and supernatants were collected. The protein concentration was measured using the Qubit Protein Broad Range Assay (Thermo Fisher Scientific). Equal amounts of the cleared lysates were resolved on NuPAGE 4–12% Bis-Tris Protein Gel with MES buffer (Thermo Fisher Scientific) and transferred to the 0.2 µm nitrocellulose membrane (Cytiva). The membrane was stained with Ponceau S to confirm equal protein loading and western blotting was performed using 1:3,000 6x-His Tag Monoclonal Antibody (MA1-21315; Thermo Fisher Scientific).

### Association of ZinP with ribosomes

The *S. pyogenes* strain Δ*zinP* + *zinP* was grown in CDM with 30 μM TPEN to mid-exponential growth phase. The culture was mixed with 0.3 mM chloramphenicol and incubated at 37°C for 5 min. Cells were collected by centrifugation and resuspended in Lysis buffer (20 mM Tris-HCl pH 8.0, 100 mM NH_4_Cl, 10 mM MgCl_2_, 0.4% Triton X-100, 0.1% NP-40, 1 mM chloramphenicol, 100 U/mL DNase I). The cells were immediately frozen in liquid nitrogen and disrupted on MM400 swing mill (Retsch). The lysates were melted on ice, cleared by centrifugation and applied to the 10–40% sucrose gradients in SW40 ultracentrifuge tubes (Beckman Coulter). The tubes were centrifuged in SW 40 Ti Swinging-Bucket Rotor (Beckman Coulter) at 35,000 rpm for 2 h at 4°C. The gradients were fractionated with Piston Gradient Fractionator (Biocomp) equipped with the FC 203B Fraction Collector (Gilson). During the fractionation, OD_260 nm_ measurements were performed using the Triax Flow Cell (Biocomp). The proteins from the fractions were precipitated with chloroform and methanol (77). The presence of ZinP in the fractions was analyzed by western blotting with the 6x-His Tag Monoclonal Antibody (MA1-21315; Thermo Fisher Scientific). In parallel, RNA was extracted from the same fractions using the Trizol reagent (Thermo Fisher Scientific) and resolved on the 2% agarose gel in TBE buffer.

### Preparation of samples for cryo-EM

The ribosome-ZinP complex was immunoprecipitated from the lysate. The *S. pyogenes* strain Δ*zinP* + *zinP-3xFLAG* was grown in CDM with 30 μM TPEN until the mid-exponential growth phase. The culture was mixed with 0.3 mM chloramphenicol and incubated at 37°C for 5 min. Cells were collected by centrifugation and resuspended in IP buffer (50 mM Tris-HCl pH 7.6, 100 mM NH_4_Cl, 10 mM MgCl_2_, 1 mM DTT). Cells were disrupted by cryo-pulverization and lysates were cleared by centrifugation as described in the previous section. The lysates were mixed with Anti-FLAG M2 Magnetic Beads (Merck) and rotated for 2 h at +4°C. The beads were washed with the IP buffer three times and elution of the ribosome-ZinP complex was performed with 0.5 mg/mL of 3x FLAG peptide in IP buffer overnight at +4°C. For the preparation of cryo-EM grids, 3.8 µL of purified ribosomal material at 3.6 A260/mL was applied to glow-discharged Quantifoil R1.2/1.3 holey carbon grids and plunged into liquid ethane using a Vitrobot Mark IV (Thermo Fisher Scientific) set at 10°C and 100% humidity.

The 50S subunits from the Δ*zinP* strain were isolated by ultracentrifugation on a 10-40% sucrose gradient as described in the previous section. The gradient fraction corresponding to the 50S subunits was collected and buffer was substituted for the Sample buffer (50 mM Tris-HCl pH 8.0, 100 mM NH_4_Cl, 10 mM MgCl_2_, 1 mM DTT) using Amicon Ultra-15 Centrifugal Filter, 30 kDa MWCO (Merck). The sample was further concentrated using Amicon Ultra-0.5 Centrifugal Filter, 30 kDa MWCO (Merck). 3.8 µL of purified ribosomal material at 12 A260/mL was applied to glow-discharged Quantifoil R1.2/1.3 holey carbon grids and plunged into liquid ethane using a Vitrobot Mark IV (Thermo Fisher Scientific) set at 10°C and 100% humidity.

### Cryo-EM data acquisition and processing

Cryo-EM data were acquired on an FEI Titan Krios G3i TEM (Thermo Fisher Scientific) operated at 300 kV and equipped with a Falcon 3EC direct electron detector. For the ZinP pull-down sample, movies were taken for 1.37 s, accumulating a total electron flux of 48 e⁻ / Å² in linear mode, distributed over nine fractions at a nominal magnification of 75,000×, giving a calibrated pixel size of 1.05 Å/pixel (SI Appendix, Table S4). For the pre-50S and 50S material of the Δ*zinP* strain, movies were taken for 0.92 s, accumulating a total electron flux of 30 e⁻ / Å² in linear mode, distributed over six fractions at a nominal magnification of 75,000×, giving a calibrated pixel size of 1.05 Å / pixel. Automated data acquisition was conducted using EPU software (Thermo Fisher Scientific). For both data sets, all image analysis steps were carried out using cryoSPARC and cryoSPARC Live (37, 38). Movie alignment was performed on-the-fly with patch motion correction (Initial Fourier crop = 0.5), and Patch CTF estimation. Only micrographs with an information limit estimated during CTF determination better than 9 Å, maximal in-frame motion below 20 pixels, and total motion below 100 pixels were considered for further analysis.

For the ZinP pull-down sample, a total of 11,718 micrographs were collected. Particles were initially picked using a blob picker, followed by on-the-fly 2D classification. The resulting 2D class averages were then used as templates for reference-based particle picking, yielding 3,122,952 particles. Initial sorting was performed at a decimated pixel size of 4.2 Å / pixel with a box size of 96 pixels. To remove false-positive particles, a multi-class ab initio reconstruction (class similarity = 0) was performed, followed by heterogeneous refinement. Hierarchical 3D variability analysis with a 10 Å low-pass filter was used to assess structural heterogeneity, enabling the identification of a mature 50S class and two distinct 70S ribosome states. Particles from well-defined classes, as well as those exhibiting structural defects, were reassigned for further clean-up. For high-resolution refinement, ribosomal particles underwent local motion correction and were reextracted at the full pixel size of 1.05 Å / pixel with a box size of 480 pixels. Non-uniform refinement with on-the-fly local and global CTF correction (including tilt and trefoil) was applied for final reconstructions. To generate a high-resolution consensus map, 50S and 70S particles were pooled and refined using local refinement with a 50S mask, resulting in a map at a global resolution of 2.6 Å. Local resolution ranges from 2.3 to 35.6 Å.

For the pre-50S and 50S material of the Δ*zinP* strain, a total of 8,681 micrographs were collected. Particles were initially picked using a blob picker, followed by on-the-fly 2D classification. Reference-based particle picking, guided by 2D class averages, yielded 1,653,300 particles. Initial sorting was performed at a decimated pixel size of 4.2 Å/pixel with a box size of 96 pixels. A multi-class ab initio reconstruction (class similarity = 0), followed by heterogeneous refinement, was used to discard false-positive particles, resulting in 1,338,173 ribosomal particles. These were refined via homogeneous refinement to generate a consensus reconstruction. Hierarchical 3D variability analysis with a 10 Å low-pass filter was performed to identify structural heterogeneity. Where necessary, heterogeneous refinement was applied after reconstructing 3D variability clusters to improve particle separation. This approach enabled the identification of eleven pre-50S states, one mature 50S class, and three 70S ribosome states. State 8 was recovered independently in two branches of the classification scheme, and particles from both branches were combined for final refinement. For high-resolution refinement, ribosomal particles underwent local motion correction and were reextracted at either a decimated pixel size of 2.10 Å/pixel (box size: 240 pixels) or the full pixel size of 1.05 Å/pixel (box size: 480 pixels). Depending on particle abundance, refinements were performed using either full or decimated pixel sizes. For well-resolved reconstructions, non-uniform refinement with on-the-fly local and global CTF correction (tilt and trefoil) was applied. For lowly populated states, non-uniform refinement was performed without CTF correction.

### Quantitative MS proteomics

*S. pyogenes* SF370 and its derivatives were grown in 25 mL of CDM or CDM supplemented with 30 µM TPEN until the mid-exponential growth phase. The cell pellets were dissolved in NP-T buffer (50 mM Na_2_HPO_4_ pH 8.0, 300 mM NaCl, 0.05% Tween 20), and bacteria were disrupted with 0.1 mm glass beads (Roth) on Fastprep-24 5G (MP Biomedicals). The lysates were cleared by centrifugation and the supernatants were collected.

10 µg of a 1:1 mixture of hydrophilic and hydrophobic carboxyl-coated paramagnetic beads (Sera-Mag, Cytiva) was added for each µg of protein. Protein binding was induced by the addition of acetonitrile to a final concentration of 70% (v/v). Samples were incubated for 10 min at room temperature. The tubes were placed on a magnetic rack, and beads were allowed to settle for 3 min. The supernatant was discarded, and beads were rinsed thrice with 80% ethanol. Beads were resuspended in a digestion buffer containing 50 mM triethylammonium bicarbonate (Sigma) and Trypsin and lysC (SERVA) in a 1:50 enzyme-to-protein ratio. Protein digestion was carried out for 14 h at 37°C. The peptide supernatant was then recovered and acidified with 2% ACN and 0.1% trifluoroacetic acid.

Label-free DIA proteomics was performed using an Orbitrap Exploris 480 mass spectrometer coupled to a 3000 RSLC nano UPLC system (Thermo Fisher Scientific) as described earlier (78), with some modifications. A total of 500 ng of peptides were loaded onto a PepMap C18 trap cartridge (300 μm inner diameter × 5 mm; Thermo Fisher Scientific) using 2% acetonitrile and 0.1% TFA at 20 μL/min and subsequently separated on a 25 cm PepSep C18 analytical column (75 μm inner diameter, 1.5 μm particle size) maintained at 50°C.

Chromatographic separation was performed at 250 nL/min over 120 min. The mobile phases consisted of 0.1% formic acid in water (solvent A) and 0.1% formic acid in 80% acetonitrile (solvent B). Solvent B was increased from 3% to 30% over 71 min and subsequently from 30% to 45% over 14 min, followed by column washing and re-equilibration.

DIA acquisition was performed with MS1 and MS2 resolutions of 60,000 and 15,000, respectively. The MS1 acquisition range was 350–1200 m/z, and MS2 spectra were acquired over 110–1800 m/z. The normalized AGC target was set to 1,000%, with a maximum injection time of 60 ms and a normalized collision energy of 35. Precursor ions were acquired using 12 m/z isolation windows with 1 m/z overlap with optimized window placement spanning 389.5–1014.5 m/z.

Raw data analysis was performed using Spectronaut (Biognosys AG, Zurich, Switzerland) version 21.0.260609.94842 in directDIA+ deep mode with reviewed UniProt databases (Streptococcus pyogenes serotype M1 – version 2024_02_05, 1690 canonical entries). Methionine oxidation and Acetyl (Protein N-term) were set as a variable, and carbamidomethylation on cysteine residues was used as a static modification. The FDR for PSM-, peptide-, and protein-level was set to 0.01. All tolerances were set to dynamic for pulsar searches. Extracted features were exported from Spectronaut for statistical analysis with MSstats (79) using default settings. For each protein, features were log-transformed, median-normalized, and fitted to a mixed-effect linear regression model for each sample (Dataset S3). The model estimated the fold change and statistical significance for all compared conditions. We used the Benjamini–Hochberg method to control for multiple testing and adjusted *p*-values for all proteins that met the fold-change cut-off. Significantly different proteins were determined using a threshold of absolute log2 fold change > 1 and an adjusted *p* < 0.05 (Dataset S4).

### Animal study ethics and approval statement

All animal experiments were performed at the University of Tennessee, an AAALAC accredited institution, and experiments were performed using accepted veterinary standards. All animal experiments were conducted under the approval of the Institutional Animal Care and Use Committee protocol no. 2937-1222 and the Institutional Biosafety Committee protocol no. 22-580-2.

### Murine model of vaginal colonization

Six-to-eight-week-old C57BL/6 or *S100A9^−/−^* mice were purchased from the Jackson Laboratory or bred in-house at the University of Tennessee. Prior to colonization, all animals were injected intraperitoneally with β-estradiol 0.5 mg/100 μL. The following day, mice were inoculated intravaginally with 1x10^7^ CFU/10 μL of WT *S. agalactiae* A909, *S. pyogenes* SF370, *E. faecalis* OG1RF, or *S. aureus* JE2 or the corresponding *zinP* mutant strains.

Daily vaginal swabs were collected from all mice and recovered bacteria were plated on CHROMagar^TM^ StrepB or CHROMagar^TM^ Staph aureus differential and selective media to enumerate bacterial burden over time. To determine bacterial burden in tissues, mice were euthanized and reproductive tissues were harvested. Tissues were added to 2 mL screwcap tubes with 1 mm zirconia beads (Biospec) and 500 μL sterile PBS. Tubes were homogenized two times for one-minute cycles, and tissue homogenates were diluted and plated on respective CHROMagar^TM^ plates and incubated at 37°C for 18 h, to quantify bacterial burden. For competition experiments, animals were challenged with a 1:1 mixture of WT and the corresponding *zinP* mutant strain and burden of each strain was monitored using antibiotic selection. Statistical analyses comparing tissue burdens were conducted using Mann-Whitney nonparametric tests and daily vaginal burdens were analyzed by two-way ANOVA with Šídák multiple comparisons test. *S. aureus* WT JE2 and the *zinP::tn* mutant (strain NE1958) are from the Nebraska Transposon mutant library and *E. faecalis* WT OG1RF and the *zinP::tn* mutant (barcode 8006741744) are kind gifts from Drs. Gary Dunny and Julia Willet (80).

### Murine model of systemic infection

Six-to-eight-week-old female C57Bl/6 or *S100A9^−/−^* mice purchased from the Jackson Laboratory or bred in-house at the University of Tennessee were inoculated by retro-orbital injection as previously described (81). Briefly, mice were anesthetized with isoflurane, and the injection site was covered with one drop of proparacaine ophthalmic solution prior to administering the retro-orbital injection of 1x10^7^ CFU *S. agalactiae* or *S. pyogenes* WT or Δ*zinP* mutant strains. Immediately after the injection, the site was covered with ophthalmic ointment. After inoculation, mice were closely monitored for the onset of clinical signs and symptoms of invasive disease including, righting reflex, breathing effort, grooming, movement and gait, posture, and the onset of neurological symptoms. At moribund status or at the experimental endpoint of 72 h for *S. agalactiae* or 144 h for *S. pyogenes*, animals were euthanized and blood and brain, heart, and lung tissues were harvested. Tissues were homogenized for one minute in 500 µL of PBS with 1 mm zirconia beads, and samples were diluted, plated on THA, and incubated at 37°C for 18 h, to measure *S. agalactiae* or *S. pyogenes* burden. Statistical analyses comparing tissue burdens were conducted using the Mann-Whitney nonparametric tests.

## Data availability

Raw sequencing reads were submitted to the European nucleotide archive under accession number PRJEB115930. Cryo-EM density maps and atomic models are stored in EMDB and PDB as follows: EMD-xxx, PDB: xxx (50S-ZinP); EMD-xxx, PDB: xxxx (50S-bL36); EMD-xxx (70S-ZinP), EMD-xxx (ZinP-consensus refinement) EMD-xxxx – EMD-xxxx (Δ*zinP*-states). The proteomics mass spectrometry data have been deposited to the ProteomeXchange Consortium via the PRIDE partner repository (log in to the PRIDE website using the following details: Project accession: PXD086762 Token: 1mwPVtrImjXq).

## Acknowledgements

This work was supported by the German Research Foundation (DFG) (Leibniz Prize to E.C.) and the Max Planck Society (to E.C.). We acknowledge the assistance of the Core Facility BioSupraMol at Freie Universität Berlin supported by the German Research Foundation (Deutsche Forschungsgemeinschaft). We thank Drs. Gary Dunny and Julia Willet for sharing the *E. faecalis* OG1RF transposon library.

## References

1. C. Andreini, L. Banci, I. Bertini, A. Rosato, Zinc through the three domains of life. J Proteome Res 5, 3173–3178 (2006).

2. K. P. Haley et al., The Human Antimicrobial Protein Calgranulin C Participates in Control of Helicobacter pylori Growth and Regulation of Virulence. Infect Immun 83, 2944–2956 (2015).

3. T. E. Kehl-Fie et al., Nutrient metal sequestration by calprotectin inhibits bacterial superoxide defense, enhancing neutrophil killing of Staphylococcus aureus. Cell Host Microbe 10, 158–164 (2011).

4. D. A. Capdevila, J. Wang, D. P. Giedroc, Bacterial Strategies to Maintain Zinc Metallostasis at the Host-Pathogen Interface. J Biol Chem 291, 20858–20868 (2016).

5. C. C. Murdoch, E. P. Skaar, Nutritional immunity: the battle for nutrient metals at the host-pathogen interface. Nat Rev Microbiol 20, 657–670 (2022).

6. M. P. Hensley, D. L. Tierney, M. W. Crowder, Zn(II) binding to Escherichia coli 70S ribosomes. Biochemistry 50, 9937–9939 (2011).

7. K. S. Makarova, V. A. Ponomarev, E. V. Koonin, Two C or not two C: recurrent disruption of Zn-ribbons, gene duplication, lineage-specific gene loss, and horizontal gene transfer in evolution of bacterial ribosomal proteins. Genome Biol 2, RESEARCH 0033 (2001).

8. E. M. Panina, A. A. Mironov, M. S. Gelfand, Comparative genomics of bacterial zinc regulons: enhanced ion transport, pathogenesis, and rearrangement of ribosomal proteins. Proc Natl Acad Sci U S A 100, 9912–9917 (2003).

9. H. Nanamiya et al., Zinc is a key factor in controlling alternation of two types of L31 protein in the Bacillus subtilis ribosome. Mol Microbiol 52, 273–283 (2004).

10. G. Akanuma, H. Nanamiya, Y. Natori, N. Nomura, F. Kawamura, Liberation of zinc-containing L31 (RpmE) from ribosomes by its paralogous gene product, YtiA, in Bacillus subtilis. J Bacteriol 188, 2715–2720 (2006).

11. S. E. Gabriel, J. D. Helmann, Contributions of Zur-controlled ribosomal proteins to growth under zinc starvation conditions. J Bacteriol 191, 6116–6122 (2009).

12. Y. Natori et al., A fail-safe system for the ribosome under zinc-limiting conditions in Bacillus subtilis. Mol Microbiol 63, 294–307 (2007).

13. C. Maeder, D. E. Draper, A small protein unique to bacteria organizes rRNA tertiary structure over an extensive region of the 50 S ribosomal subunit. J Mol Biol 354, 436–446 (2005).

14. N. Fischer et al., Structure of the E. coli ribosome-EF-Tu complex at <3 A resolution by Cs-corrected cryo-EM. Nature 520, 567–570 (2015).

15. R. Shirakawa, K. Ishikawa, K. Furuta, C. Kaito, Knockout of ribosomal protein RpmJ leads to zinc resistance in Escherichia coli. PLoS One 18, e0277162 (2023).

16. M. Ueta, C. Wada, A. Wada, YkgM and YkgO maintain translation by replacing their paralogs, zinc-binding ribosomal proteins L31 and L36, with identical activities. Genes Cells 25, 562–581 (2020).

17. T. Hard, A. Rak, P. Allard, L. Kloo, M. Garber, The solution structure of ribosomal protein L36 from Thermus thermophilus reveals a zinc-ribbon-like fold. J Mol Biol 296, 169–180 (2000).

18. S. Lilleorg et al., Bacterial ribosome heterogeneity: Changes in ribosomal protein composition during transition into stationary growth phase. Biochimie 156, 169–180 (2019).

19. M. R. Hemm et al., Small stress response proteins in Escherichia coli: proteins missed by classical proteomic studies. J Bacteriol 192, 46–58 (2010).

20. V. G. Pederick et al., ZnuA and zinc homeostasis in Pseudomonas aeruginosa. Sci Rep 5, 13139 (2015).

21. W. Liu et al., Assessment of Bona Fide sRNAs in Staphylococcus aureus. Front Microbiol 9, 228 (2018).

22. P. Briaud, J. Schumacher, M. Whiteley, Discovery of Staphylococcus aureus small RNAs highly expressed during human chronic infection. mBio 10.1128/mbio.00637-26, e0063726 (2026).

23. M. Charbonnier et al., A Zur-dependent regulatory RNA involved in maintaining zinc homeostasis in Staphylococcus aureus. Nucleic Acids Res 54, gkag894 (2026).

24. L. C. C. Cook, H. Hu, M. Maienschein-Cline, M. J. Federle, A Vaginal Tract Signal Detected by the Group B Streptococcus SaeRS System Elicits Transcriptomic Changes and Enhances Murine Colonization. Infect Immun 86 (2018).

25. L. R. Burcham et al., Genomic Analyses Identify Manganese Homeostasis as a Driver of Group B Streptococcal Vaginal Colonization. mBio 13, e0098522 (2022).

26. M. J. Sullivan et al., Dual RNA sequencing of group B Streptococcus-infected human monocytes reveals new insights into host-pathogen interactions and bacterial evasion of phagocytosis. Sci Rep 13, 2137 (2023).

27. L. Zhu et al., Gene fitness landscape of group A streptococcus during necrotizing myositis. J Clin Invest 129, 887–901 (2019).

28. R. V. Wilkening, C. Langouet-Astrie, M. M. Severn, M. J. Federle, A. R. Horswill, Identifying genetic determinants of Streptococcus pyogenes-host interactions in a murine intact skin infection model. Cell Rep 42, 113332 (2023).

29. A. Dintilhac, G. Alloing, C. Granadel, J. P. Claverys, Competence and virulence of Streptococcus pneumoniae: Adc and PsaA mutants exhibit a requirement for Zn and Mn resulting from inactivation of putative ABC metal permeases. Mol Microbiol 25, 727–739 (1997).

30. K. A. Edmonds, M. R. Jordan, D. P. Giedroc, COG0523 proteins: a functionally diverse family of transition metal-regulated G3E P-loop GTP hydrolases from bacteria to man. Metallomics 13 (2021).

31. A. Gaballa, J. D. Helmann, Identification of a zinc-specific metalloregulatory protein, Zur, controlling zinc transport operons in Bacillus subtilis. J Bacteriol 180, 5815–5821 (1998).

32. M. Sanson et al., Adhesin competence repressor (AdcR) from Streptococcus pyogenes controls adaptive responses to zinc limitation and contributes to virulence. Nucleic Acids Res 43, 418–432 (2015).

33. M. Melet, et al., Adaptation to zinc restriction in Streptococcus agalactiae: role of the ribosomal protein and zinc-importers regulated by AdcR. mSphere 9, e0061424 (2024).

34. L. N. Lam, D. N. Brunson, J. J. Molina, A. L. Flores-Mireles, J. A. Lemos, The AdcACB/AdcAII system is essential for zinc homeostasis and an important contributor of Enterococcus faecalis virulence. Virulence 13, 592–608 (2022).

35. D. K. Shumaker, L. R. Vann, M. W. Goldberg, T. D. Allen, K. L. Wilson, TPEN, a Zn2+/Fe2+ chelator with low affinity for Ca2+, inhibits lamin assembly, destabilizes nuclear architecture and may independently protect nuclei from apoptosis in vitro. Cell Calcium 23, 151–164 (1998).

36. W. M. McShan, R. E. McLaughlin, A. Nordstrand, J. J. Ferretti, Vectors containing streptococcal bacteriophage integrases for site-specific gene insertion. Methods in Cell Science 20, 51–57 (1998).

37. A. Punjani, J. L. Rubinstein, D. J. Fleet, M. A. Brubaker, cryoSPARC: algorithms for rapid unsupervised cryo-EM structure determination. Nat Methods 14, 290–296 (2017).

38. A. Punjani, D. J. Fleet, 3D variability analysis: Resolving continuous flexibility and discrete heterogeneity from single particle cryo-EM. J Struct Biol 213, 107702 (2021).

39. T. Arai et al., Single methylation of 23S rRNA triggers late steps of 50S ribosomal subunit assembly. Proc Natl Acad Sci U S A 112, E4707–4716 (2015).

40. A. Seffouh, R. Nikolay, J. Ortega, Critical steps in the assembly process of the bacterial 50S ribosomal subunit. Nucleic Acids Res 52, 4111–4123 (2024).

41. M. D. Valentino et al., Genes contributing to Staphylococcus aureus fitness in abscess- and infection-related ecologies. mBio 5, e01729–01714 (2014).

42. R. A. Keogh et al., Global Annotation, Expression Analysis, and Stability of Candidate sRNAs in Group B Streptococcus. mBio 12, e0280321 (2021).

43. L. C. C. Cook et al., Transcriptomic Analysis of Streptococcus pyogenes Colonizing the Vaginal Mucosa Identifies hupY, an MtsR-Regulated Adhesin Involved in Heme Utilization. mBio 10 (2019).

44. L. R. Burcham, Z. M. Burcham, M. S. Akbari, J. L. Metcalf, K. S. Doran, Interrelated Effects of Zinc Deficiency and the Microbiome on Group B Streptococcal Vaginal Colonization. mSphere 7, e0026422 (2022).

45. L. R. Burcham et al., Identification of Zinc-Dependent Mechanisms Used by Group B Streptococcus To Overcome Calprotectin-Mediated Stress. mBio 11 (2020).

46. A. Pulk et al., Ribosome reactivation by replacement of damaged proteins. Mol Microbiol 75, 801–814 (2010).

47. R. Nikolay et al., Snapshots of native pre-50S ribosomes reveal a biogenesis factor network and evolutionary specialization. Mol Cell 81, 1200–1215 e1209 (2021).

48. S. Saha et al., A zinc-free alternative ribosomal protein RpsN.2 confers survival advantage to group A streptococcus during Zn scarcity. Infect Immun 93, e0044225 (2025).

49. L. R. Brown et al., AdcAII of Streptococcus pneumoniae Affects Pneumococcal Invasiveness. PLoS One 11, e0146785 (2016).

50. C. Durmort et al., Deletion of the Zinc Transporter Lipoprotein AdcAII Causes Hyperencapsulation of Streptococcus pneumoniae Associated with Distinct Alleles of the Type I Restriction-Modification System. mBio 11 (2020).

51. A. L. McFarland, N. Bhattarai, M. Joseph, M. E. Winkler, J. E. Martin, Cellular Mn/Zn Ratio Influences Phosphoglucomutase Activity and Capsule Production in Streptococcus pneumoniae D39. J Bacteriol 203, e0060220 (2021).

52. S. B. Schnoor, P. Neubauer, M. Gimpel, Recent insights into the world of dual-function bacterial sRNAs. Wiley Interdiscip Rev RNA 10.1002/wrna.1824, e1824 (2023).

53. L. M. Luke, K. Papenfort, One transcript, two functions: the emerging roles of dual-function RNAs. Microlife 6, uqaf034 (2025).

54. M. Blum et al., InterPro: the protein sequence classification resource in 2025. Nucleic Acids Res 53, D444–D456 (2025).

55. E. W. Sayers et al., Database resources of the National Center for Biotechnology Information in 2026. Nucleic Acids Res 54, D20–D27 (2026).

56. I. Letunic, P. Bork, Interactive Tree of Life (iTOL) v6: recent updates to the phylogenetic tree display and annotation tool. Nucleic Acids Res 52, W78–W82 (2024).

57. F. Sievers et al., Fast, scalable generation of high-quality protein multiple sequence alignments using Clustal Omega. Mol Syst Biol 7, 539 (2011).

58. P. Gouet, E. Courcelle, D. I. Stuart, F. Metoz, ESPript: analysis of multiple sequence alignments in PostScript. Bioinformatics 15, 305–308 (1999).

59. M. N. Price, A. P. Arkin, A fast comparative genome browser for diverse bacteria and archaea. PLoS One 19, e0301871 (2024).

60. K. Gera, K. S. McIver, Laboratory growth and maintenance of Streptococcus pyogenes (the Group A Streptococcus, GAS). Curr Protoc Microbiol 30, Unit 9D 2 (2013).

61. J. M. Lambert, R. S. Bongers, M. Kleerebezem, Cre-lox-based system for multiple gene deletions and selectable-marker removal in Lactobacillus plantarum. Appl Environ Microbiol 73, 1126–1135 (2007).

62. R. Silva-Rocha et al., The Standard European Vector Architecture (SEVA): a coherent platform for the analysis and deployment of complex prokaryotic phenotypes. Nucleic Acids Res 41, D666–675 (2013).

63. A. Le Rhun, Y. Y. Beer, J. Reimegard, K. Chylinski, E. Charpentier, RNA sequencing uncovers antisense RNAs and novel small RNAs in Streptococcus pyogenes. RNA Biol 13, 177–195 (2016).

64. T. A. Hooven, M. Bonakdar, A. B. Chamby, A. J. Ratner, A Counterselectable Sucrose Sensitivity Marker Permits Efficient and Flexible Mutagenesis in Streptococcus agalactiae. Appl Environ Microbiol 85 (2019).

65. F. Molder et al., Sustainable data analysis with Snakemake. F1000Res 10, 33 (2021).

66. T. F. Wulff, R. Ahmed-Begrich, K. Hahnke, M. Jahn, E. Charpentier, Novel assembly of the SF370 strain of the important human pathogen Streptococcus pyogenes serotype M1. Microbiol Resour Announc 14, e0119724 (2025).

67. A. Dobin et al., STAR: ultrafast universal RNA-seq aligner. Bioinformatics 29, 15–21 (2013).

68. P. Danecek et al., Twelve years of SAMtools and BCFtools. Gigascience 10 (2021).

69. T. Smith, A. Heger, I. Sudbery, UMI-tools: modeling sequencing errors in Unique Molecular Identifiers to improve quantification accuracy. Genome Res 27, 491–499 (2017).

70. Y. Liao, G. K. Smyth, W. Shi, featureCounts: an efficient general purpose program for assigning sequence reads to genomic features. Bioinformatics 30, 923–930 (2014).

71. S. Andrews (2010) FastQC: A Quality Control Tool for High Throughput Sequence Data ([Online]. Available online at: http://www.bioinformatics.babraham.ac.uk/projects/fastqc/).

72. P. Ewels, M. Magnusson, S. Lundin, M. Kaller, MultiQC: summarize analysis results for multiple tools and samples in a single report. Bioinformatics 32, 3047–3048 (2016).

73. F. Ramirez et al., deepTools2: a next generation web server for deep-sequencing data analysis. Nucleic Acids Res 44, W160–165 (2016).

74. M. I. Love, W. Huber, S. Anders, Moderated estimation of fold change and dispersion for RNA-seq data with DESeq2. Genome Biol 15, 550 (2014).

75. Y. Benjamini, Y. Hochberg, Controlling the false discovery rate: a practical and powerful approach to multiple testing. Journal of the Royal statistical society: series B (Methodological) 57, 289–300 (1995).

76. A. Zhu, J. G. Ibrahim, M. I. Love, Heavy-tailed prior distributions for sequence count data: removing the noise and preserving large differences. Bioinformatics 35, 2084–2092 (2019).

77. D. Wessel, U. I. Flugge, A method for the quantitative recovery of protein in dilute solution in the presence of detergents and lipids. Anal Biochem 138, 141–143 (1984).

78. D. Ignatov et al., RNA-binding protein YebC enhances translation of proline-rich amino acid stretches in bacteria. Nat Commun 16, 6262 (2025).

79. M. Choi et al., MSstats: an R package for statistical analysis of quantitative mass spectrometry-based proteomic experiments. Bioinformatics 30, 2524–2526 (2014).

80. J. L. Dale et al., Comprehensive Functional Analysis of the Enterococcus faecalis Core Genome Using an Ordered, Sequence-Defined Collection of Insertional Mutations in Strain OG1RF. mSystems 3 (2018).

81. J. da Conceicao Mendonca, S. Lumsdaine, L. R. Burcham, Comparison of lateral tail vein and retro-orbital venous sinus as routes of inoculation to study Group B streptococcal systemic infection. Microbiol Spectr 13, e0210424 (2025).

82. P. S. Novichkov et al., RegPrecise 3.0--a resource for genome-scale exploration of transcriptional regulation in bacteria. BMC Genomics 14, 745 (2013).

