## Supplementary material for "The bacterial small protein ZinP is required for efficient ribosome assembly during zinc limitation": SI Appendix, Fig. S1-S13, Table S1-S4

[a] Max Planck Unit for the Science of Pathogens, Berlin, Germany
[b] Binghamton Biofilm Research Center, Binghamton University, Binghamton, NY USA
[c] Department of Microbiology, University of Tennessee, Knoxville, TN USA
[d] Section of Pediatric Critical Care Medicine, Department of Pediatrics, University of Colorado School of Medicine, Aurora CO USA
[e] Research Center of Electron Microscopy and Core Facility BioSupraMol, Freie Universität Berlin, Berlin, Germany
[f] Laboratory of Structural Biochemistry, Institute of Chemistry and Biochemistry, Freie Universität Berlin, Berlin, Germany
[g] Department of Obstetrics and Gynecology, University of Tennessee Health Sciences Center, College of Medicine, Knoxville, TN USA
[h] Institute of Biology, Humboldt-Universität zu Berlin, Berlin, Germany
[1] D.I. and N.A.F. contributed equally to this work
[2] To whom correspondence may be addressed. Email: lcook@binghamton.edu; lburcham@utk.edu; research@emmanuelle-charpentier.org


**This PDF file includes:**

Figures S1 to S13
Tables S1 to S4

**Other supporting materials for this manuscript include the following:**

Dataset S1: Differential expression analysis of RNA-seq data
Dataset S2: Gene expression measured by RNA-seq in RPM (Reads per million) values
Dataset S3: Differential abundance analysis of mass spectrometry data
Dataset S4: Protein expression measured by mass spectrometry in log2 of signal intensities

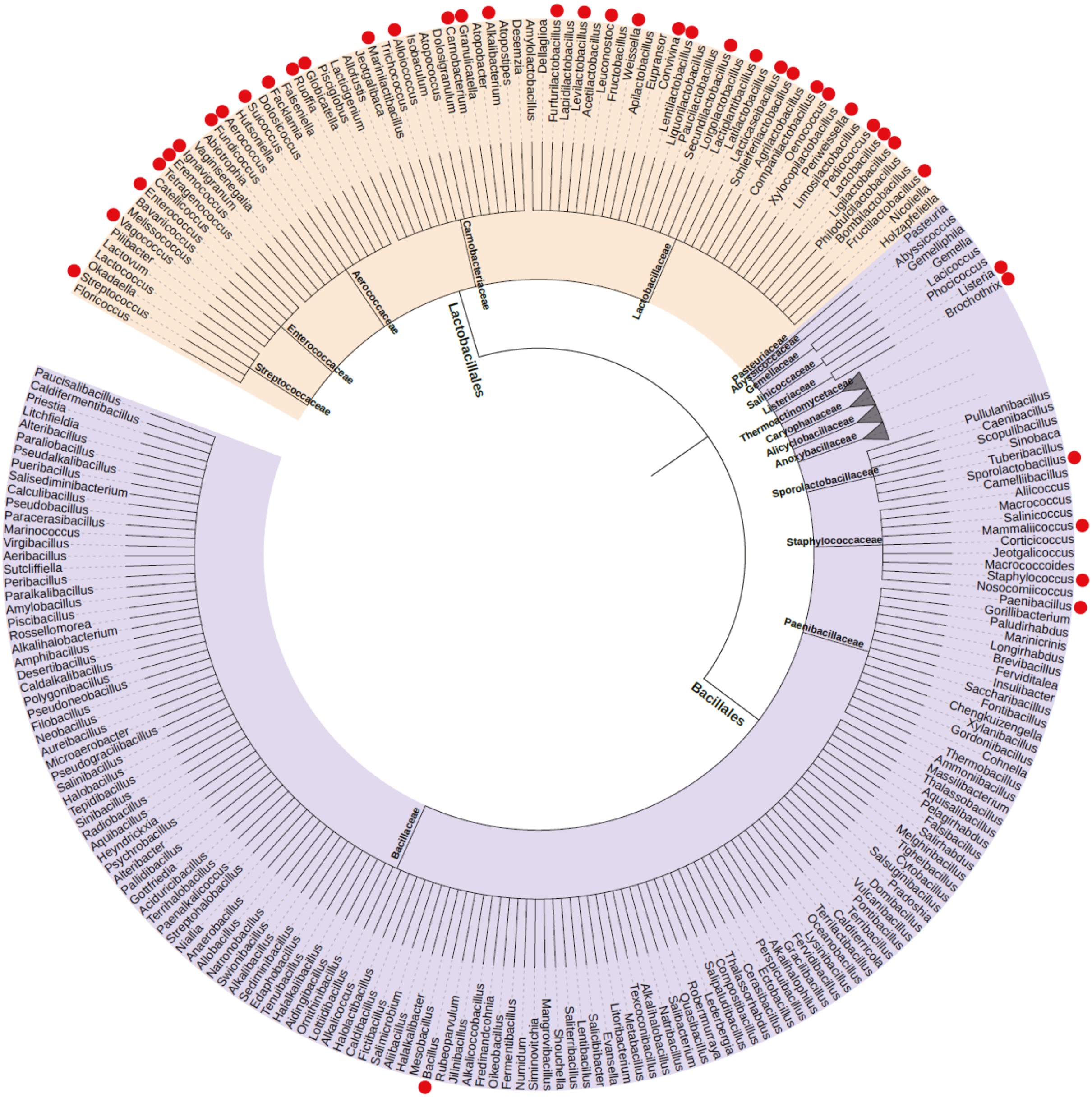


**Figure S1. Phylogenetic distribution of *zinP*.** Phylogenetic tree of genera belonging to the class Bacilli is based on the NCBI taxonomy (April 2026). The red dots indicate the genera in which at least one species has an annotated homolog of the *zinP* gene.

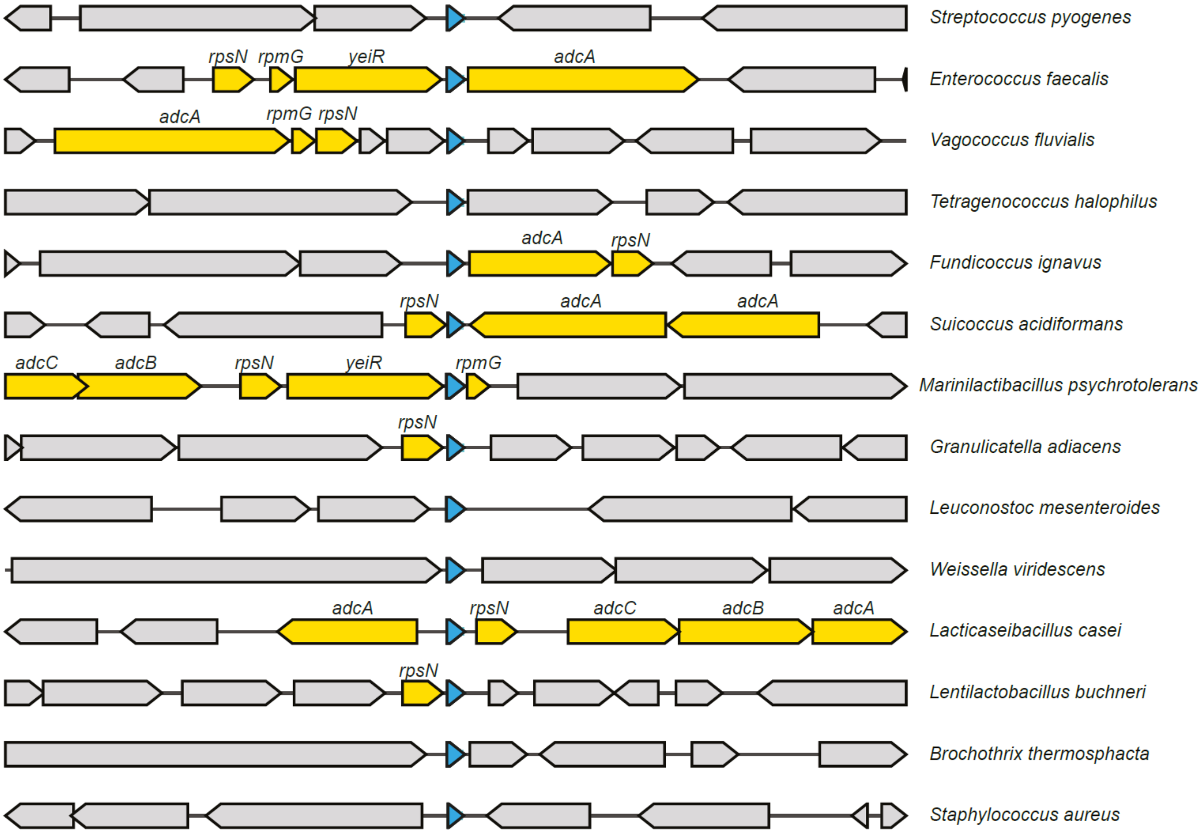


**Figure S2. Analysis of the genetic neighborhood of *zinP*.** Genes located near *zinP* were identified using the *fast.genomics* web server. Results for species belonging to different genera are presented. The *zinP* genes are shown as blue triangles, and the genes located upstream and downstream are shown as arrows. Genes involved in zinc homeostasis are indicated in yellow.

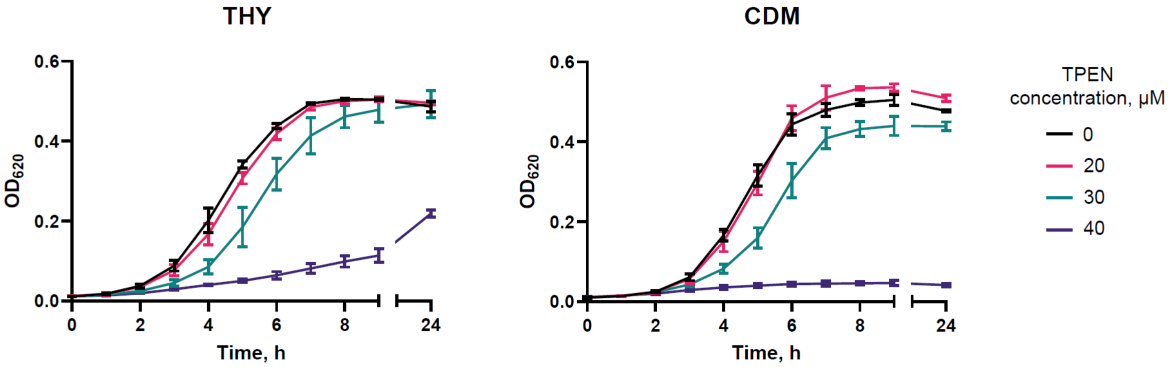


**Figure S3. Titration of TPEN concentration.** The WT strain of *S. pyogenes* SF370 was grown in THY and CDM supplemented with the indicated concentrations of TPEN and the growth curves were plotted. The data represent the mean and standard deviation (SD) of three biological replicates.

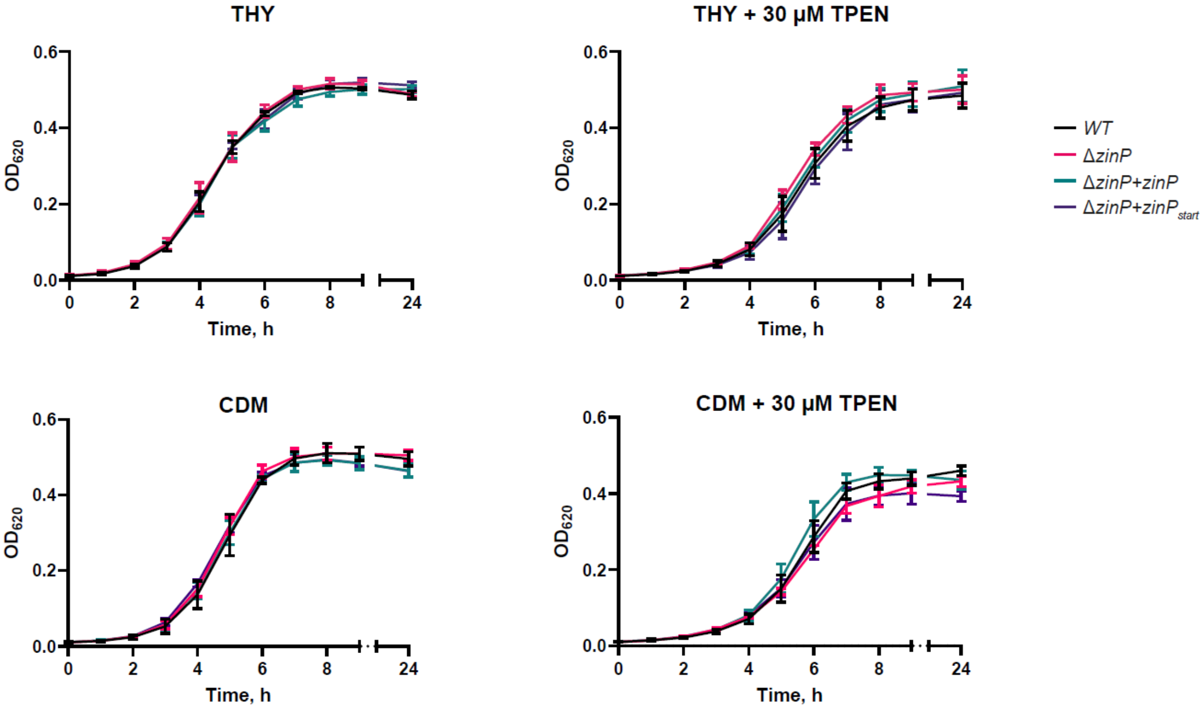


**Figure S4. Effect of TPEN on the growth of *zinP* mutants.** Growth curves of the WT, Δ*zinP*, Δ*zinP* + *zinP* and Δ*zinP* + $zinP_{start}$ strains of *S. pyogenes* in THY and CDM in the presence of 30 µM TPEN. The data represent the mean and standard deviation (SD) of three biological replicates.

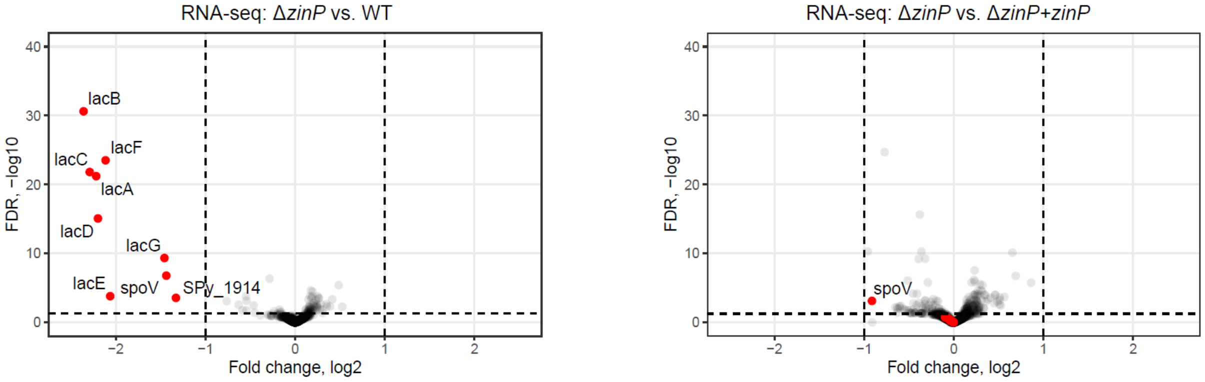


**Figure S5. Volcano plots showing the effect of the *zinP* deletion on mRNA expression.** The WT, Δ*zinP* and Δ*zinP* + *zinP* strains of *S. pyogenes* were grown in CDM with 30 µM TPEN until the mid-exponential growth phase, after which gene expression was analyzed by RNA-seq. Gene expression in the Δ*zinP* strain was compared to that of the WT (left plot) and the complementation strain Δ*zinP* + *zinP* (right plot). Genes showing a statistically significant difference when comparing the Δ*zinP* to the WT are shown as red dots on both plots. No genes were found to be differentially expressed when comparing the Δ*zinP* to the Δ*zinP* + *zinP* strain.

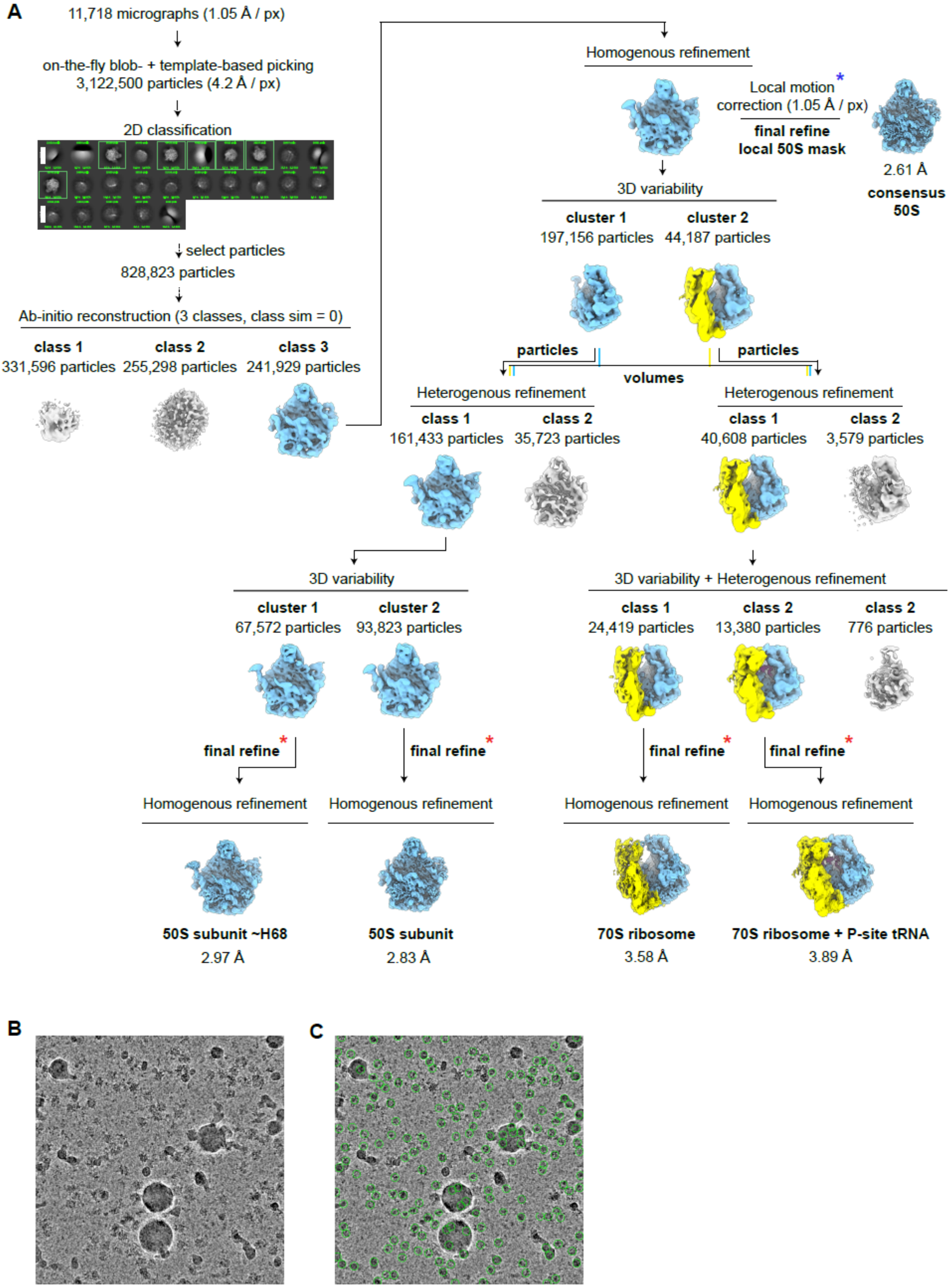



**Figure S6. Sorting scheme of the ZinP pull-down dataset. (A)** 11,718 micrographs were pre-processed in CryoSPARC Live using patch-motion correction (Fourier-cropping = 0.5) and patch-CTF correction (resolution range: 12 Å – 4 Å). Particles were first selected using a blob picker with a particle diameter ranging from 140 to 220 Å, followed by on-the-fly 2D classification and template selection for template-based particle picking. Particles were extracted with a box size of 192 Å pixels and binned on-the-fly to 96 Å pixels for an initial pixel size of 4.2 Å. False-positive particles were initially discarded using 2D classification, followed by multi-class ab-initio reconstruction. The ribosomal particles were aligned to a consensus 50S map. For the final refinements, these particles were used for Local Motion correction, using unbinned frames. Heterogeneity was identified using hierarchical 3D variability analysis. Herein, particles assigned to 50S and 70S ribosomes were individually subjected to Heterogenous refinement using 50S and 70S bait volumes. When necessary, cluster volumes were used for a Heterogenous refinement to re-assign particles after clustering. Final reconstructions were achieved using unbinned particle subsets and Non-uniform refinement (Local CTF correction + Global CTF correction). **(B)** Representative micrograph low-pass filtered to 20 Å. **(C)** The corresponding particle-picks are shown in green.

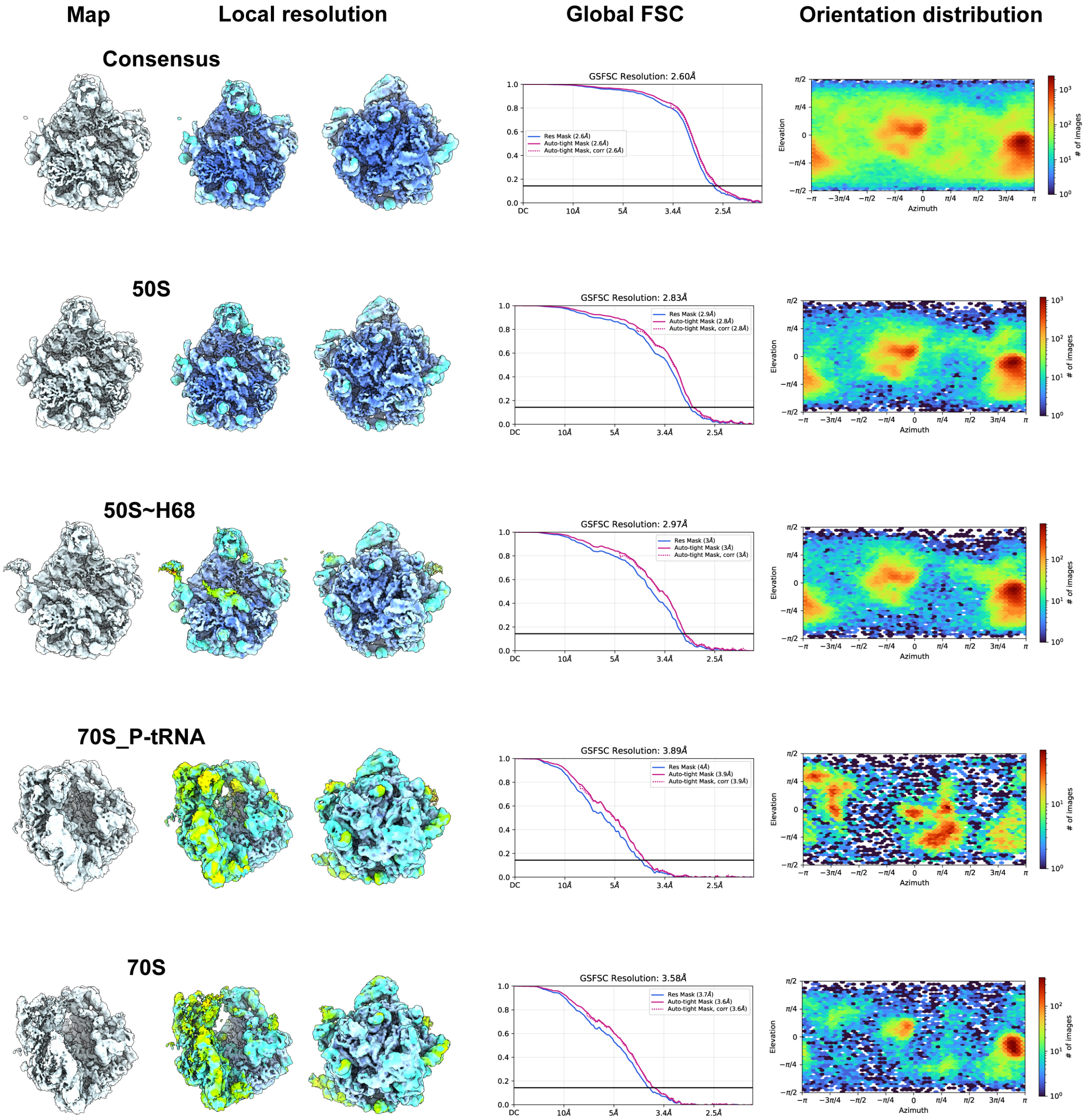



**Figure S7. Final cryo-EM maps, local and global resolutions, and orientation distributions of the ZinP pull-down data set.** The reconstructed 50S and 70S states are shown. For each state, the unsharpened cryo-EM map is shown alongside the corresponding local-resolution map, displayed in crown and back views. Local resolution is color-coded on a continuous scale from 2 Å (blue) through 4 Å (light blue), 5 Å (turquoise), 6 Å (light green), and 7 Å (chartreuse), to 9 Å (gold) and 11 Å (crimson). The global Fourier shell correlation (FSC) curve is also shown, with the estimated global resolution indicated at the FSC = 0.143 threshold, together with the angular distribution plot of particle orientations from the final reconstruction.

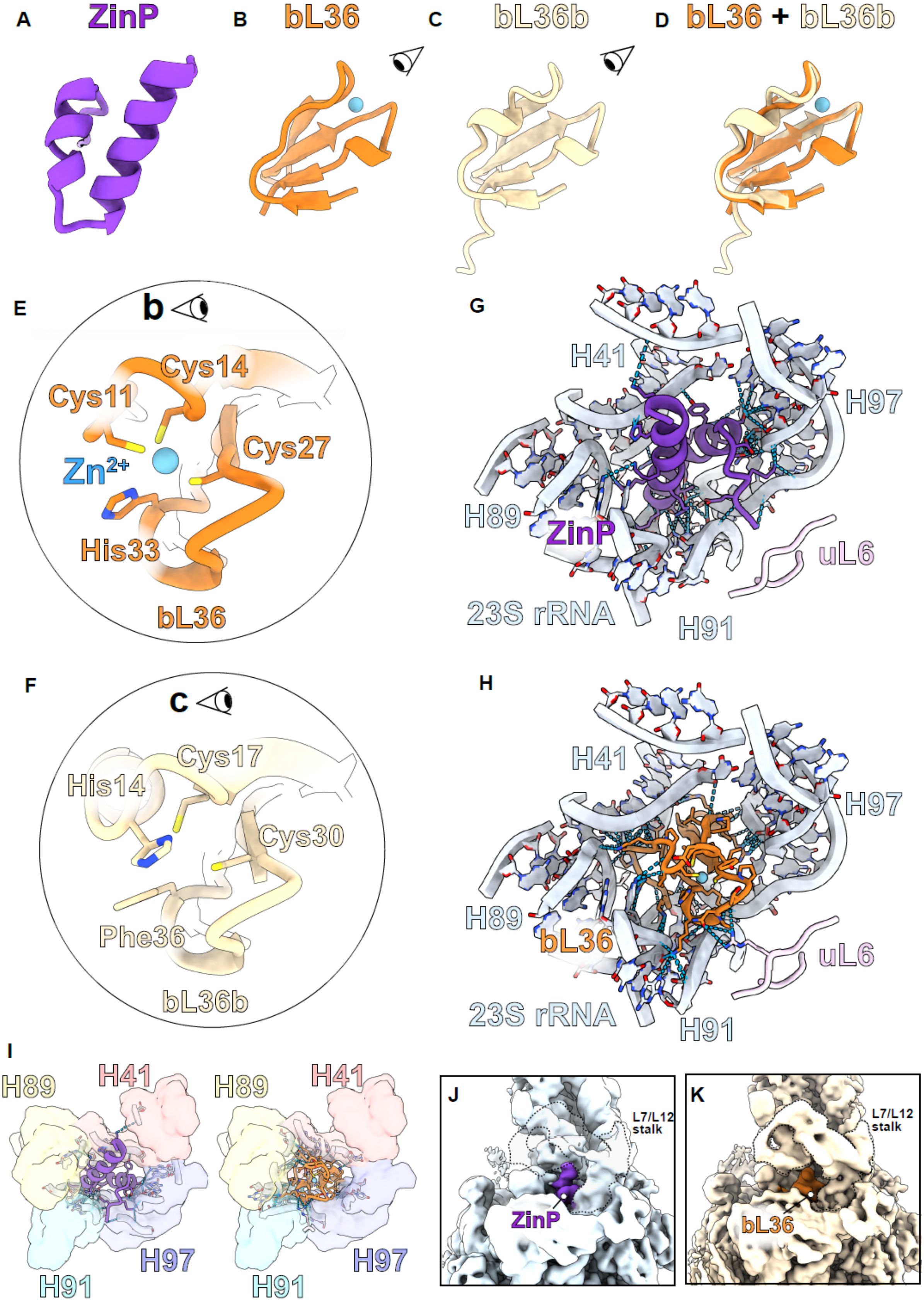


**Figure S8. Comparison of ZinP, bL36, and bL36b. (A)** Atomic model of ZinP in *S. pyogenes*. **(B)** Atomic model of bL36 with its coordinated Zn2+ ion in *S. pyogenes*. **(C)** Atomic model of bL36b, the $Zn^{2+}$-independent paralog of bL36 in *E. coli*. **(D)** Overlay of atomic models of bL36 (*S. pyogenes*) and bL36b (*E. coli*). **(E, F)** Close-up views of the $Zn^{2+}$ coordination motif in *S. pyogenes* bL36 (E) and its absence in *E. coli* bL36b (Alphafold: AF-Q1RFQ0-F1) (F). **(G, H)** Hydrogen bonding networks of ZinP

(G) and bL36 (H) with the 23S rRNA helices in *S. pyogenes*. Hydrogen bonds are visualized using blue-dotted lines. **(I)** Positioning and interactions of ZinP (left) and bL36 (right) at the junctions of 23S rRNA helices in *S. pyogenes*. Simulated density maps of the individual helices at 5 Å resolution are differently colored. Hydrogen bonds are visualized using blue-dotted lines. **(J, K)** Absence (ZinP, J) and presence (bL36, K) of stable L7/L12 stalk helices in *S. pyogenes*.

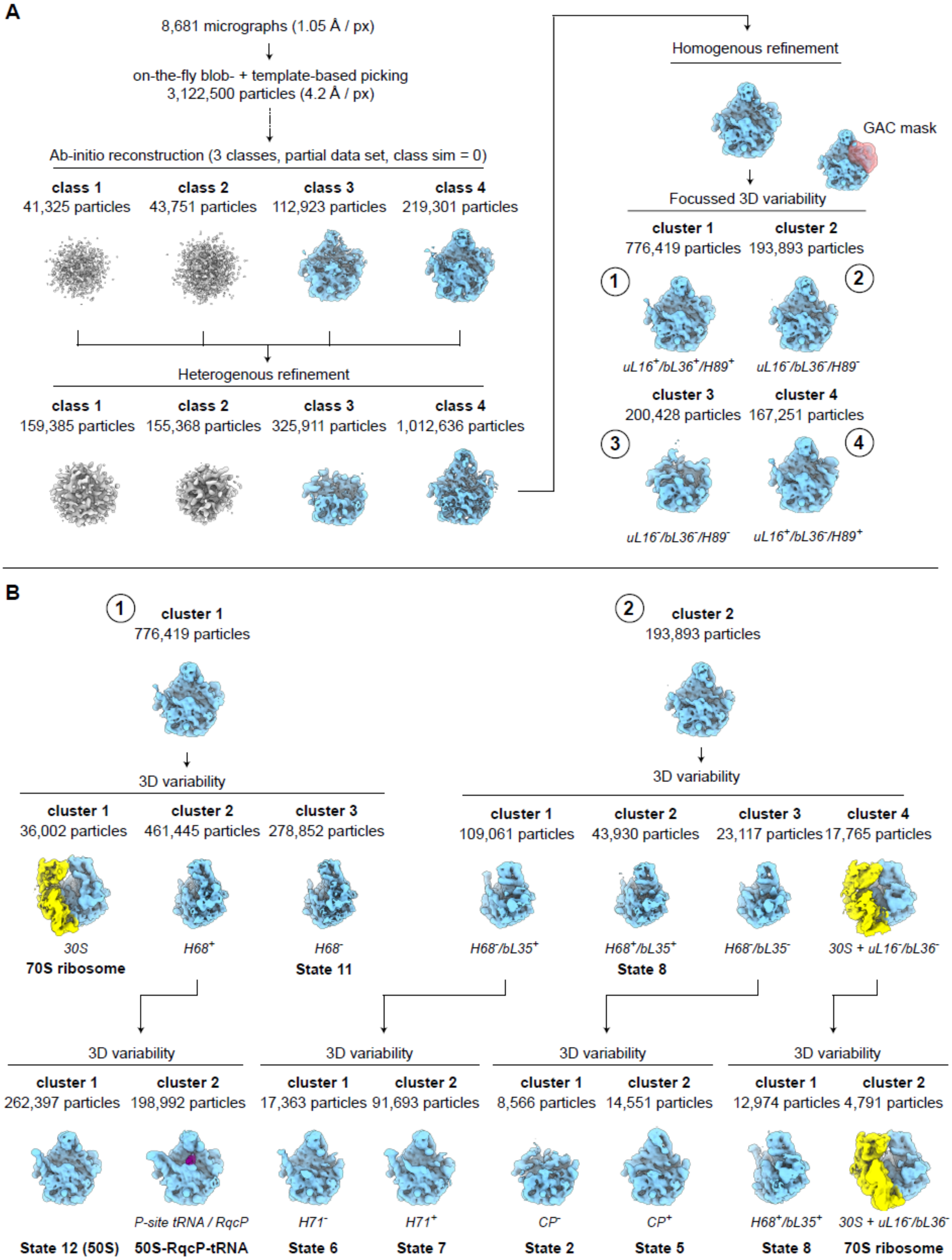

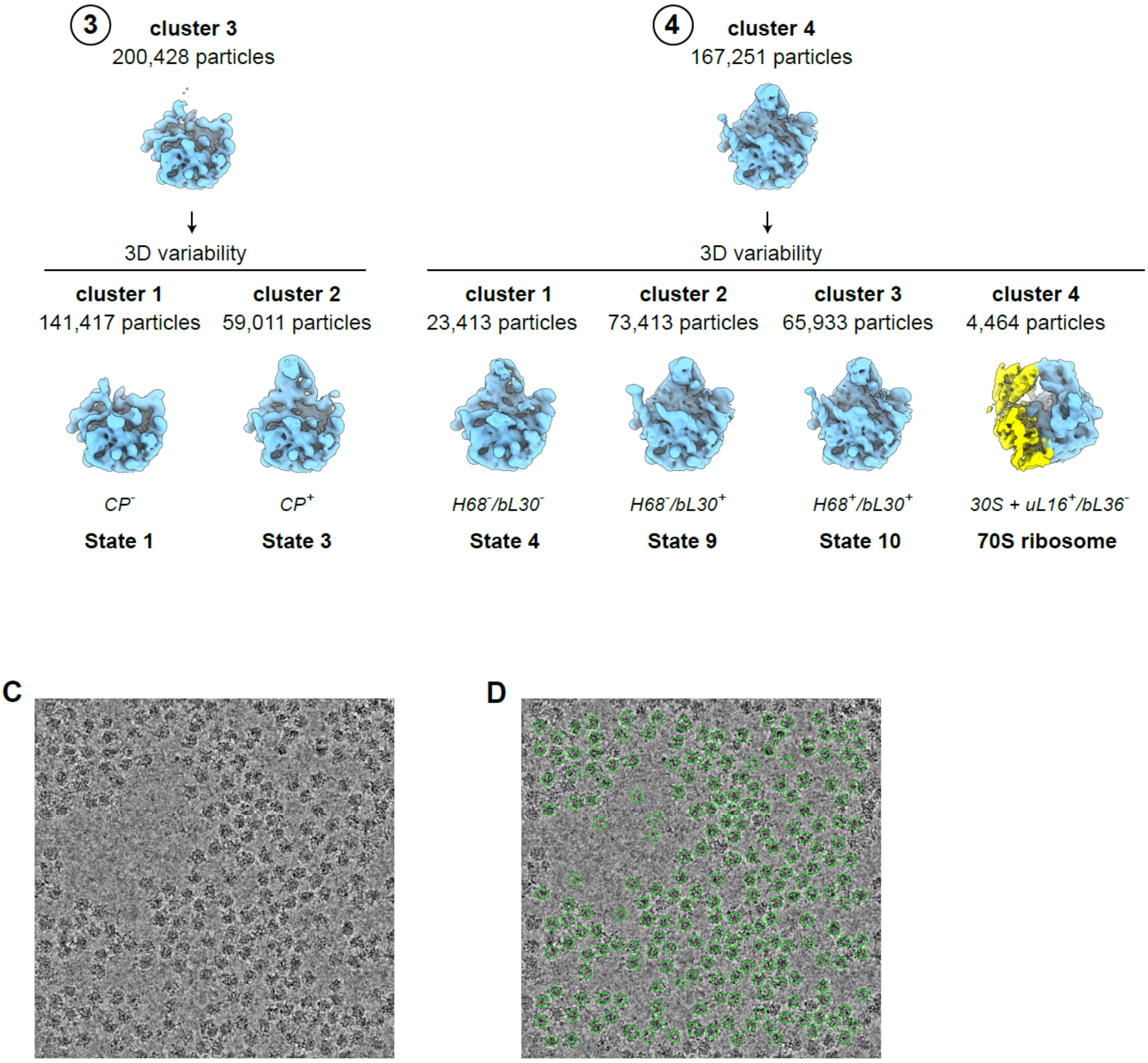


**Figure S9. Sorting scheme of the Δ*zinP* data set. (A)** 8,681 micrographs were pre-processed in CryoSPARC Live using patch-motion correction (Fourier-cropping = 0.5) and patch-CTF correction (resolution range: 12 Å – 4 Å). Particles were first selected using a blob picker with a particle diameter ranging from 140 to 220 Å, followed by on-the-fly 2D classification and template selection for template-based particle picking. The particles were extracted with a box size of 192 Å pixels and binned on-the-fly to 96 Å pixels for an initial pixel size of 4.2 Å. Initial volumes were generated using multi-class ab-initio reconstruction (class similarity = 0) using a subset of all particles, followed by heterogenous refinement using all particles to discard false-positives. The ribosomal particles were aligned to a consensus 50S map. Initial variability was sorted using a focus mask, centering the GTPase-associated center (GAC) to identify heterogeneity of uL6, uL16, bL36 and H89-93 of the 23S ribosomal RNA. The main classes are labeled with numbered circles. Variable features specific to each classification are shown in italics. **(B)** Further Heterogeneity was identified using hierarchical 3D variability analysis. For final refinements, these particles were used for Local Motion correction, using unbinned frames. Particle subsets were then subjected to Non-uniform refinement (Local CTF correction + Global CTF correction). The final states are indicated in bold. Particles belonging to state 8 were pooled for final refinement. **(C)** Representative micrograph low-pass filtered to 20 Å. **(D)** The corresponding particle-picks are shown in green.

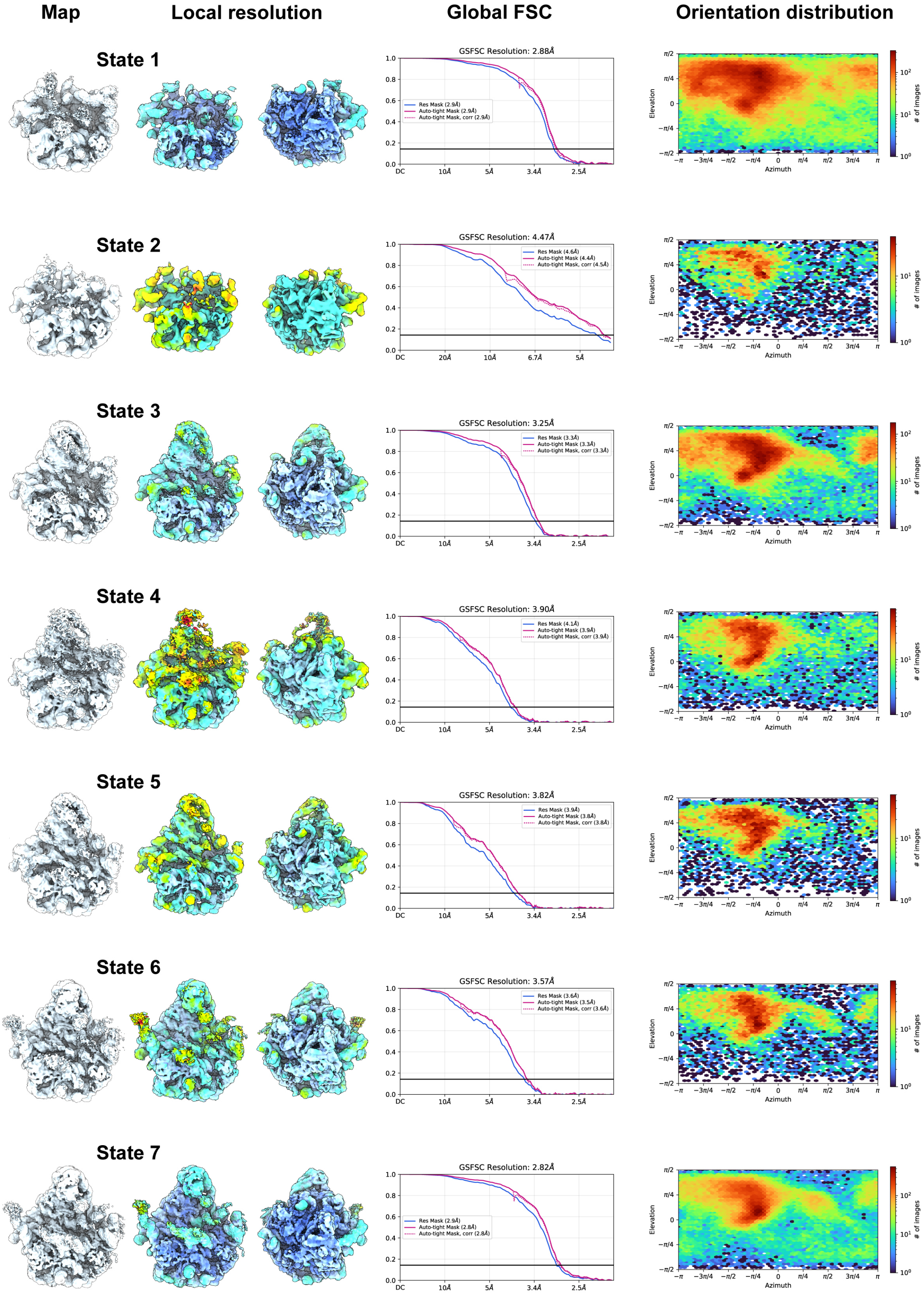

Map
Local resolution
Global FSC
Orientation distribution
State 1
GSFSC Resolution: 2.88Å
Res Mask (2.9Å)
Auto-tight Mask (2.9Å)
Auto-tight Mask, corr (2.9Å)
1.0 0.8 0.6 0.4 0.2 0.0
DC 10Å 5Å 3.4Å 2.5Å
Elevation
$\pi/2$ $\pi/4$ 0 $-\pi/4$ $-\pi/2$
$-\pi$ $-3\pi/4$ $-\pi/2$ $-\pi/4$ 0 $\pi/4$ $\pi/2$ $3\pi/4$ $\pi$
Azimuth
$10^2$ $10^1$ $10^0$
# of images
State 2
GSFSC Resolution: 4.47Å
Res Mask (4.6Å)
Auto-tight Mask (4.4Å)
Auto-tight Mask, corr (4.5Å)
1.0 0.8 0.6 0.4 0.2 0.0
DC 20Å 10Å 6.7Å 5Å
Elevation
$\pi/2$ $\pi/4$ 0 $-\pi/4$ $-\pi/2$
$-\pi$ $-3\pi/4$ $-\pi/2$ $-\pi/4$ 0 $\pi/4$ $\pi/2$ $3\pi/4$ $\pi$
Azimuth
$10^1$ $10^0$
# of images
State 3
GSFSC Resolution: 3.25Å
Res Mask (3.3Å)
Auto-tight Mask (3.3Å)
Auto-tight Mask, corr (3.3Å)
1.0 0.8 0.6 0.4 0.2 0.0
DC 10Å 5Å 3.4Å 2.5Å
Elevation
$\pi/2$ $\pi/4$ 0 $-\pi/4$ $-\pi/2$
$-\pi$ $-3\pi/4$ $-\pi/2$ $-\pi/4$ 0 $\pi/4$ $\pi/2$ $3\pi/4$ $\pi$
Azimuth
$10^2$ $10^1$ $10^0$
# of images
State 4
GSFSC Resolution: 3.90Å
Res Mask (4.1Å)
Auto-tight Mask (3.9Å)
Auto-tight Mask, corr (3.9Å)
1.0 0.8 0.6 0.4 0.2 0.0
DC 10Å 5Å 3.4Å 2.5Å
Elevation
$\pi/2$ $\pi/4$ 0 $-\pi/4$ $-\pi/2$
$-\pi$ $-3\pi/4$ $-\pi/2$ $-\pi/4$ 0 $\pi/4$ $\pi/2$ $3\pi/4$ $\pi$
Azimuth
$10^1$ $10^0$
# of images
State 5
GSFSC Resolution: 3.82Å
Res Mask (3.9Å)
Auto-tight Mask (3.8Å)
Auto-tight Mask, corr (3.8Å)
1.0 0.8 0.6 0.4 0.2 0.0
DC 10Å 5Å 3.4Å 2.5Å
Elevation
$\pi/2$ $\pi/4$ 0 $-\pi/4$ $-\pi/2$
$-\pi$ $-3\pi/4$ $-\pi/2$ $-\pi/4$ 0 $\pi/4$ $\pi/2$ $3\pi/4$ $\pi$
Azimuth
$10^1$ $10^0$
# of images
State 6
GSFSC Resolution: 3.57Å
Res Mask (3.6Å)
Auto-tight Mask (3.5Å)
Auto-tight Mask, corr (3.6Å)
1.0 0.8 0.6 0.4 0.2 0.0
DC 10Å 5Å 3.4Å 2.5Å
Elevation
$\pi/2$ $\pi/4$ 0 $-\pi/4$ $-\pi/2$
$-\pi$ $-3\pi/4$ $-\pi/2$ $-\pi/4$ 0 $\pi/4$ $\pi/2$ $3\pi/4$ $\pi$
Azimuth
$10^1$ $10^0$
# of images
State 7
GSFSC Resolution: 2.82Å
Res Mask (2.9Å)
Auto-tight Mask (2.8Å)
Auto-tight Mask, corr (2.8Å)
1.0 0.8 0.6 0.4 0.2 0.0
DC 10Å 5Å 3.4Å 2.5Å
Elevation
$\pi/2$ $\pi/4$ 0 $-\pi/4$ $-\pi/2$
$-\pi$ $-3\pi/4$ $-\pi/2$ $-\pi/4$ 0 $\pi/4$ $\pi/2$ $3\pi/4$ $\pi$
Azimuth
$10^2$ $10^1$ $10^0$
# of images

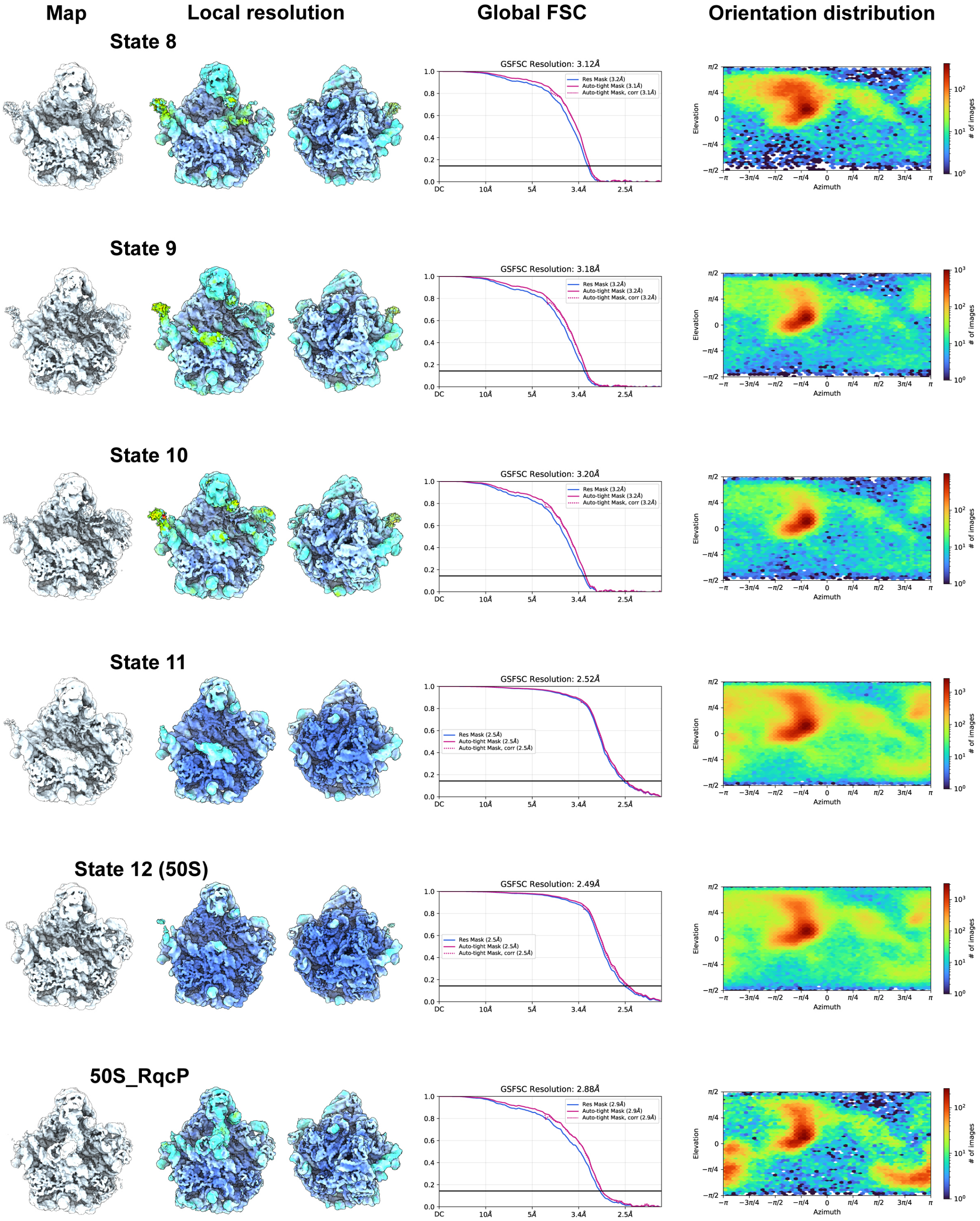


**Figure S10. Final cryo-EM maps, local and global resolutions, and orientation distributions of the Δ*zinP* data set.** The reconstructed states are arranged in order of increasing structural completeness. For each state, the unsharpened cryo-EM map is shown alongside the corresponding local-resolution map, displayed in crown and back views. Local resolution is color-coded on a continuous scale from 2 Å (blue) through 4 Å (light blue), 5 Å (turquoise), 6 Å (light green), and 7 Å (chartreuse), to 9 Å (gold) and 11 Å (crimson). The global Fourier shell correlation (FSC) curve is also shown, with the estimated global resolution indicated at the FSC = 0.143 threshold, together with the angular distribution plot of particle orientations from the final reconstruction.

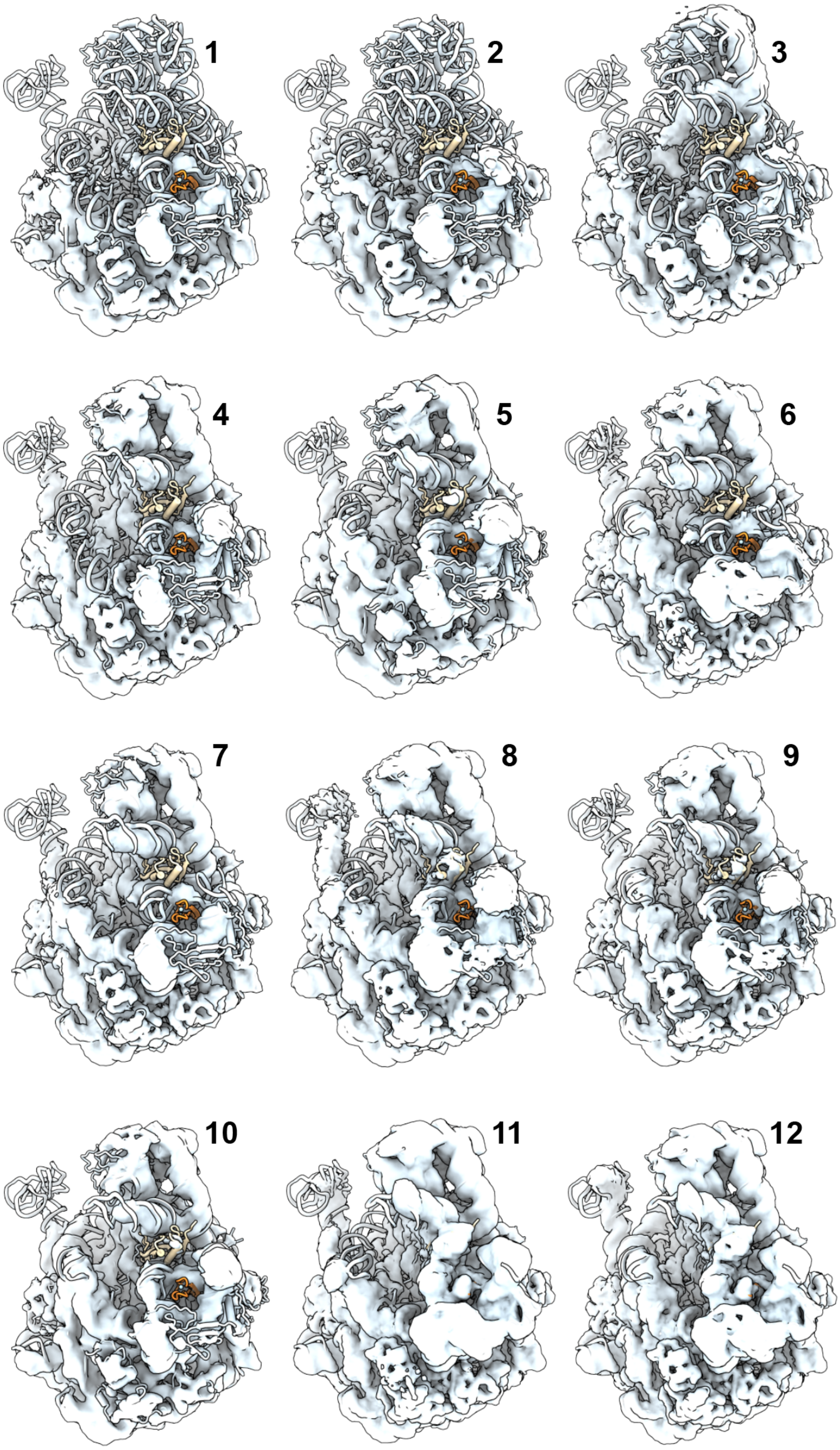


**Figure S11. Cryo-EM maps of the identified pre50S and 50S states of the ∆*zinP* dataset.** An atomic model of the mature 50S subunit is shown in each state to highlight the partially unstructured sites. The maps are shown in light grey with a decimated pixel size of 2.12 Å / pixel. ZinP is shown in orange, and uL16 – in beige.

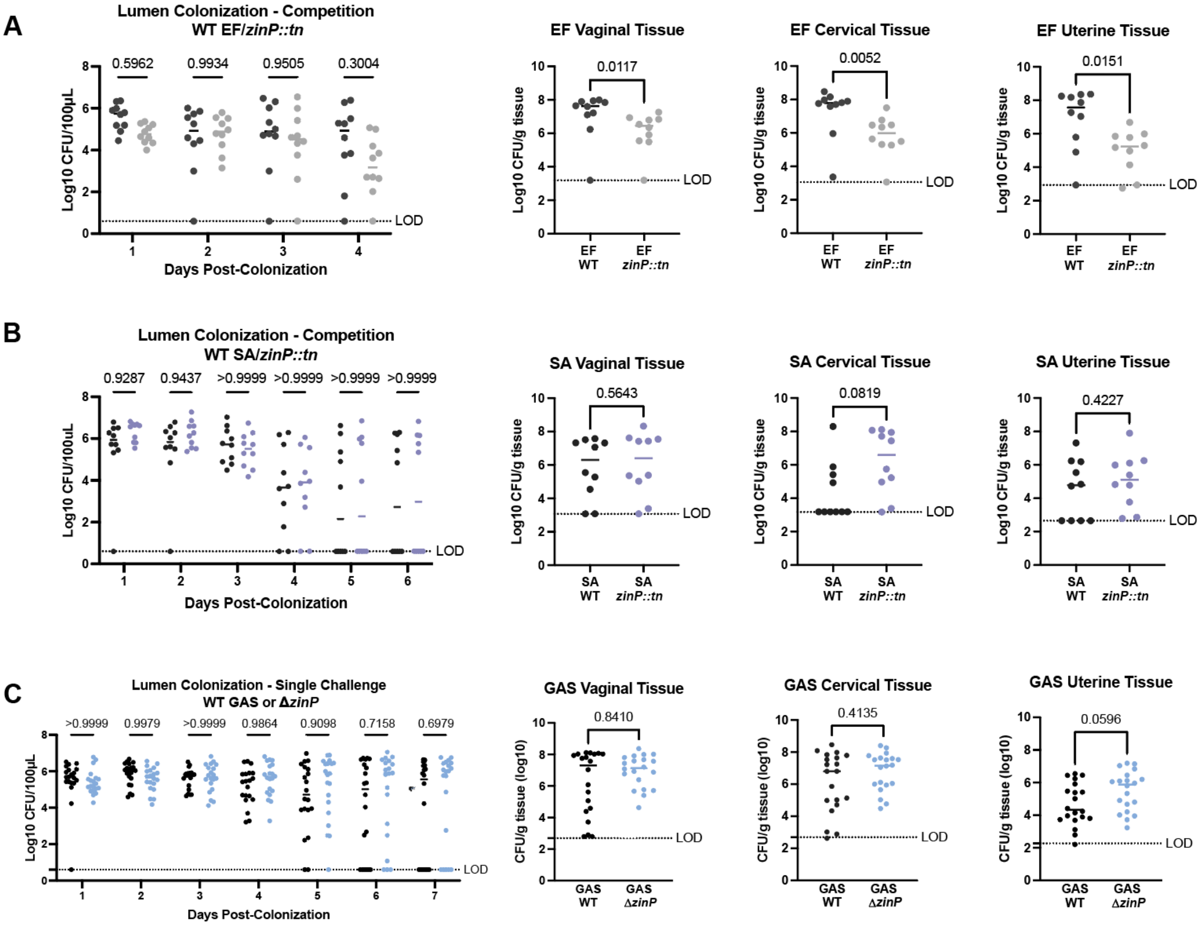


**Figure S12. Mouse infection with *E. faecalis* (EF), *S. aureus* (SA), and *S. pyogenes* (GAS).** Bacterial burdens from the vaginal lumen or reproductive tissues of WT C57BL/6 animals challenged intravaginally with **(A)** *E. faecalis* OG1RF WT (black circles) and *zinP::tn* (grey circles), **(B)** *S. aureus* JE2 WT (black circles) and *zinP::tn* (purple circles), or **(C)** *S. pyogenes* SF370 WT (black circles) or Δ*zinP* (blue circles). Animals challenged with *E. faecalis* or *S. aureus* received a 1:1 mixture of the WT and mutant strains upon inoculation. Horizontal dashed lines represent the limit of detection (LOD). Each data point represents an individual biological replicate ((A) n = 10 mice infected with 1:1 mixture of WT and *zinP::tn* EF; (B) n = 10 mice infected with 1:1 mixture of WT and *zinP::tn* SA; (C) n = 20 mice infected with WT and n = 20 mice infected with Δ*zinP* GAS). Statistical analyses comparing tissue burdens were conducted using Mann-Whitney nonparametric tests and daily vaginal burdens were analyzed by two-way ANOVA with Šídák multiple comparisons test. Statistical significance is indicated with *p*-values.

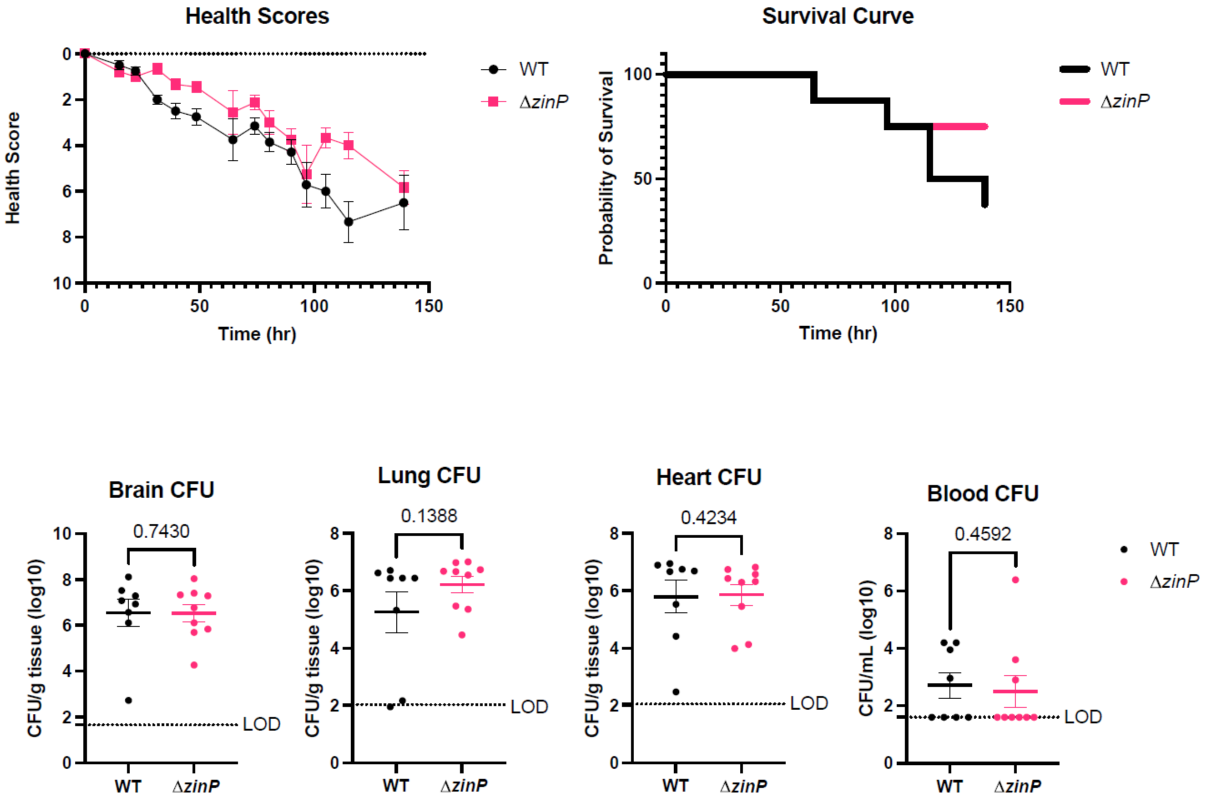


**Figure S13. *S. pyogenes* systemic infection.** Bacterial burdens from blood, heart, lung, and brains of WT C57BL/6 animals challenged retro-orbitally with *S. pyogenes* SF370 WT (black circles) or Δ*zinP* (magenta circles). The horizontal dashed lines represent the limit of detection (LOD). Each data point represents an individual biological replicate (n = 8 mice infected with WT, n = 9 mice infected with Δ*zinP* *S. pyogenes*). Statistical significance was determined using Mann-Whitney test with *p*-values indicated.

**Table S1.** Oligonucleotides used in this study.

| Code | Name | Sequence |
| --- | --- | --- |
| ***zinP* deletion is *S. pyogenes*** | | |
| OLEC12060 | zinP_up_F | ACCCGGGGATCCTCTAGAGGTAAACTTGACGGTGCT |
| OLEC12061 | zinP_up_R | TGTATGCTATACGAACGGTAATTTTACTTTTTATCTCTCCAAATTTAAGTC |
| OLEC12062 | zinP_dw_F | GCATACATTATACGAACGGTACATAAAATAGTTAACTGGTAAAGTATT |
| OLEC12063 | zinP_dw_R | AAGCTTGCATGCCTGCAGAGGGAGAAGTGATTTCCATTA |
| OLEC1932 | erm_F | TACCGTTCGTATAATGTATGCTATACGAAGTTATTTATTTCCTCCCGTTAAATAATAGATAACTATTAAA |
| OLEC1943 | erm_R | TACCGTTCGTATAGCATACATTATACGAAGTTATCCGTAGCGGTTTTCAAAATTTGCAACC |
| OLEC11705 | pSEVA_F | CTGCAGGCATGCAAGCTTG |
| OLEC11700 | pSEVA_R | TCTAGAGGATCCCCGGGTACC |
| ***zinP* complementation and mutagenesis in *S.* pyogenes** | | |
| OLEC13384 | zinP_loc_F | CTATTACGTCTAGATGTGTGATCCAACTATTTCTATGC |
| OLEC13385 | zinP_loc_R | CATTAATGGGATCCTGTGTATACAAAAAGGCTAAGATG |
| OLEC13386 | p7INT_F | GCATAGAAATAGTTGGATCACACATCTAGACGTAATAGC |
| OLEC13387 | p7INT_R | CATCTTAGCCTTTTTGTATACACAGGATCCCATTAATG |
| OLEC13400 | His6_F | GTGATGATGTTTTTTACCGTAACGTTTG |
| OLEC13401 | His6_R | CATCACCACTAAATTTTACTTTTTATCTCTCCAAA |
| OLEC14535 | 3FLAG_F | TCATGATATCGACTACAAAGATGACGACGATAAATAGTAAGATTTTACTTTTTATCTCTCC |
| OLEC14536 | 3FLAG_R | TCTTTATAATCACCGTCATGGTCTTTGTAGTCGGTACCTTTTTTACCGTAACGTTTG |
| OLEC14793 | AdcR_F | AGATTCTATTTTATGCTATACTTATTTTTG |
| OLEC14794 | AdcR_R | TGGTAAAGTATTTTATGACAAATTC |
| OLEC15659 | start_F | GGCAGAAAAAACTGACTTATC |
| OLEC15660 | start_R | CTATTATCCTCCTAAATATAAATTATTAACG |
| **qRT-PCR** | | |
| NF165 | GBS_gyrA_F | ACGAGTTTTATCGATTACGCC |
| NF166 | GBS_gyrA_R | AGGTTTATCAGGTGTCACACC |
| LC231 | GBS_zinP_F | CAGACCTATCGTCAGCCTATCG |
| LC232 | GBS_zinP_R | TTTTTACCGTAACGTTTGTACTCA |
| RW1 | GAS_gyrA_F | GGCCTTGATTGCTGACTTATCT |
| RW2 | GAS_gyrA_R | GGCGTGGGTTAGCGTATTT |
| RW116 | GAS_zinP_F | CTTATCGTCAGCTTACAGAAGACT |
| RW117 | GAS_zinP_R | CCGTAACGTTTGTACTCGTGA |
| NF404 | OG1RF_gyrA_F | TCATTGACTACGCAATGAGTG |
| NF405 | OG1RF_gyrA_R | GTGTGGTTTATCAGGGGTTAC |
| NF406 | OG1RF_zinP_F | TTATCTAGCGCTTATCGTCG |
| NF407 | OG1RF_zinP_R | TCTTTTGTTTATTGCGCTTATGTTC |
| NF408 | Sau_gyrA_F | GATTATGCGATGAGTGTTATCG |
| NF409 | Sau_gyrA_R | ATGATTTATCCGGTGTCATACC |
| NF410 | Sau_zinP_F | GATTTACAGACTGCTCGTCG |
| NF411 | Sau_zinP_R | TTTCGCTCTTTTATGTTGCTTA |
| **Northern blotting** | | |
| OLEC288 | NB_5S_rRNA | CTAAGCGACTACCTTATCTCA |
| OLEC15688 | NB_zinP | GGGACTTTTCAGTCTTCTGTAAGCTGACGATAAGTCAG |

**Table S2.** Plasmids used in this study.

| Code | Description |
| --- | --- |
| pEC2992 | pSEVA141_Spy_RS01290up-lox71-erm-lox66-Spy_RS01290dw |
| pEC2997 | p7INTΔlacZ_Spy_RS01290:His6 |
| pEC3095 | p7INTΔlacZ_Spy_RS01290:3xFLAG |
| pEC3210 | p7INTΔlacZα-GTTAA(-63:-59)AGATT-Spy_RS01290:His6 |
| pEC3212 | p7INTΔlacZα-T(2)A-Spy_RS01290:His6 |
| pMBsacB | pHY304 with p23-sacB cassette cloned into AvaII site, for sucrose-counter-selectable GBS mutagenesis |
| pNF040 | pMBsacB plasmid with cassette required for allelic exchange of SAK_RS00910::catR |

**Table S3.** Strains used in this study.

| Species | Code | Strain | Genotype |
| --- | --- | --- | --- |
| **Wild-type strains** | | | |
| *S. pyogenes* | NZ131 | *S. pyogenes* WT | NZ131 (M49 serotype) |
| *S. agalactiae* | A909 | *S. agalactiae* WT | Wild-type *S. agalactiae* type Ia/c clinical isolate CC1 |
| *E. faecalis* | OG1RF | *E. faecalis* WT | Wild-type *E. faecalis* OG1RF |
| *S. aureus* | JE2 | *S. aureus* WT | *S. aureus* JE2. Plasmid cured derivative of strain LAC USA300 isolate |
| *S. pyogenes* | EC2224 | *S. pyogenes* WT | SF370 (M1 serotype) |
| **Mutant strains** | | | |
| *S. pyogenes* | EC3256 | Δ*zinP* | SF370 ΔSpy_RS01290::lox72 |
| *S. pyogenes* | EC3549 | Δ*zinP* + *zinP* | SF370 ΔSpy_RS01290::lox72<br>SPy_S01::p7INT-Spy_RS01290:His6 |
| *S. pyogenes* | EC3728 | Δ*zinP* + *zinP-3xFLAG* | SF370 ΔSpy_RS01290::lox72<br>SPy_S01::p7INT-Spy_RS01290:3xFLAG |
| *S. pyogenes* | EC3875 | Δ*zinP* + $zinP_{AdcR}$ | SF370 ΔSpy_RS01290::lox72<br>SPy_S01::p7INT-GTTAA(-63:-59)AGATT-Spy_RS01290:His6 |
| *S. pyogenes* | EC3877 | Δ*zinP* + $zinP_{start}$ | SF370 ΔSpy_RS01290::lox72<br>SPy_S01::p7INT-T(2)A-Spy_RS01290:His6 |
| *S. agalactiae* | A909Δ*zinP* | Δ*zinP* | A909 Δsak_RS00910::cat |
| *E. faecalis* | OG1RF<br>Plate 31 C11 | *zinP*::tn | Insertion into nt position 2605014 from Dunny lab OG1RF Tn library plate 31, C11 |
| *S. aureus* | NE1958 | *zinP*::tn | *S. aureus* JE2 with transposon insertion in B7H15_13390 |

**Table S4.** Cryo-EM data collection, refinement and validation statistics

| | 50S-ZinP<br>EMDB-xxx<br>PDB xxx |
| --- | --- |
| **Data collection and processing** | |
| Magnification | 75,000x |
| Voltage (kV) | 300 |
| Electron exposure (e–/$Å^2$) | 48 |
| Defocus range (μm) | -0.5-2.0 |
| Pixel size (Å) | 1.05 |
| Symmetry imposed | C1 |
| Initial particle images (no.) | 3,122,500 |
| Final particle images (no.) | 93,823 |
| Map resolution (Å) | 2.6 |
| FSC threshold | 0.143 |
| Map resolution range (Å) | 2.3-35.646 |
| **Refinement** | |
| Initial model used (PDB code) | In preparation |
| Model resolution (Å)<br>FSC threshold | 2.8<br>0.143 |
| Model resolution range (Å) | 2.8-3.1 |
| Map sharpening *B* factor ($Å^2$) | -79.5 |
| Model composition<br>Non-hydrogen atoms<br>Protein residues<br>Ligands | <br>87,771<br>2,992<br>0 |
| *B* factors ($Å^2$)<br>Protein<br>Ligand | <br>-64.69<br>0 |
| R.m.s. deviations<br>Bond lengths (Å)<br>Bond angles (°) | <br>0.007 (0)<br>0.702 (0) |
| Validation<br>MolProbity score<br>Clashscore<br>Poor rotamers (%) | <br>1.77<br>7.9<br>0 |
| Ramachandran plot<br>Favored (%)<br>Allowed (%)<br>Disallowed (%) | <br>95.1<br>4.66<br>0.24 |
